# Sub-picomolar intermittent molecular monitoring with a mechanically actuated single-molecule continuous sensor

**DOI:** 10.64898/2026.12.15.774280

**Authors:** Benjamin Wollant, Jenny Ji, Steven Yee, Linus Hein, Magnus Bauer, Brian Zhong, Alex Dunn, H. Tom Soh

## Abstract

Affinity-based molecular sensors offer a promising strategy for the continuous measurement of a wide range of biomarkers. However, it remains difficult to achieve continuous monitoring of analytes with very low physiological concentrations (picomolar or below). This is due to the affinity-kinetics tradeoff—ultra-high affinity is typically associated with very slow dissociation rates, making it challenging or impossible to achieve clinically useful temporal resolution with traditional bulk equilibrium approaches. As a solution, we have developed a mechanically actuated single-molecule continuous sensor (MASCS), which employs bivalent nanoswitch receptors. MASCS enables single-molecule resolution of receptor-target binding, with a force-induced reset mechanism that overcomes the slow dissociation problem and prevents receptor saturation. We also apply pre-equilibrium analysis to our single-molecule binding data, which allows us to achieve sub-picomolar sensitivity with temporal resolution on the order of tens of minutes. After developing a comprehensive state space modelling framework, we experimentally confirm that we can achieve such ultra-sensitive continuous detection of platelet-derived growth factor (PDGF)-BB in buffer for >9 hours. Given the modular nature of the nanoswitch architecture, we believe that MASCS should offer a generalizable approach for continuously monitoring a variety of low-abundance analytes.

## INTRODUCTION

Real-time biosensors capable of continuous molecular measurements could deliver meaningful advancements in health monitoring (1–5), in-patient care (6,7), and early disease detection (3,5–7). In principle, affinity-based sensors that rely on specific and reversible target-binding by receptors such as antibodies or aptamers could offer a generalizable strategy for the continuous measurement of a wide range of physiologically relevant molecular biomarkers (5). Most of the affinity-based continuous sensors reported to date utilize bulk equilibrium readouts (8–15), in which the fraction of receptor bound at equilibrium is transduced to a detectable signal that is then used as a proxy for target concentration. For targets with endogenous concentrations in the nanomolar to millimolar range, target-receptor equilibration typically occurs on the order of seconds to minutes, which is usually fast enough to accurately track physiological fluctuations of the target molecule (9,10). However, many clinically important biomarkers occur at picomolar or lower concentrations, including troponins for myocardial infarction (7,16), insulin for diabetes (17), and cytokines for systemic inflammation (6). For such low-abundance analytes, sensor performance faces a critical ‘affinity-kinetics tradeoff’ (18). Higher affinity receptors confer greater sensitivity, but high affinity is typically associated with slow target-receptor dissociation. At low target concentrations, this results in target-receptor equilibration times that are slower than the natural physiological fluctuations of the analyte in question, which can occur at timescales ranging from tens of minutes to an hour. The resulting sensors are therefore impractical for continuous monitoring of low-abundance clinically relevant analytes.

Several groups have now made efforts to develop continuous sensing platforms that can overcome this affinity-kinetics tradeoff. One approach entails the use of pre-equilibrium analysis (19), which utilizes the kinetic response of receptor-target binding to infer target concentration before the system has reached equilibrium. Such strategies are promising, but their accuracy suffers in scenarios where the change in fraction bound is small or if the sensor has a low signal-to-noise ratio—particularly when there is a high initial fraction bound at a given time-point. Additionally, such pre-equilibrium methods require a well characterized and consistent relationship between sensor signal and receptor fraction bound, which can be difficult to achieve with ensemble-based readouts due to sensor drift (20,21) and signal variance across sensors. A second approach uses electrochemical molecular pendulum (MP) sensors, which generate signals based on changes in the hydrodynamic drag experienced by MP constructs upon receptor-target binding (14,15,22). Reports on MP sensors describe the detection of remarkably low ensemble fractions of receptors bound (14) (0.001–0.0001%) to achieve sensitive detection of sub-picomolar analytes using receptors with nanomolar affinity (22). This ultra-sensitivity enables the use of lower-affinity receptors with faster equilibration times (tens of minutes), and the authors have also reported an active-reset mechanism (22) to address the limitations of the affinity-kinetics tradeoff. A third approach employs biosensing by particle motion (BPM) sensors (23–26) in which the motion of thousands of receptor-functionalized particles is used to observe binding interactions between particle-linked receptors, target molecules, and a functionalized surface. Each functionalized particle acts as a digital ‘channel’ reporting on the binding of tens to hundreds of receptors, essentially creating a digital OR gate for receptors on the particle that enables sensitive detection with lower affinity receptors. Although BPM sensors provide a digital readout of particle-binding events, they do not typically offer single-molecule resolution of individual receptors. Such sensors were recently used to achieve reversible, intermittent sensing of lactoferrin at mid-picomolar concentrations (31 pM) with a 10-min equilibration time by incorporating custom receptors with desirable kinetic properties (27). Despite the promise of these approaches, there are only limited options for overcoming the affinity-kinetics tradeoff and achieving continuous detection of low-picomolar to femtomolar concentrations of analytes with acceptable temporal resolution.

In this work, we report a mechanically actuated single-molecule continuous sensor (MASCS) for the monitoring of low-abundance analytes, which uses a bivalent receptor to achieve sub-picomolar sensitivity with temporal resolution on the order of tens of minutes. MASCS combines three key capabilities to achieve low-abundance molecular monitoring. First, MASCS provides digital single-molecule resolution at the level of individual receptors, which we achieve by leveraging a bead-linked implementation of the previously described nanoswitch platform (28,29). Second, MASCS employs force-induced partial reset of the bivalent nanoswitch to overcome the problems of slow dissociation and receptor saturation in high affinity receptors. This is achieved by generating a drag force on the linked bead under fluidic flow to create tension in the nanoswitch construct, thereby greatly increasing its effective off-rate. Finally, we use a strategy called single-molecule subsetting to achieve simple pre-equilibrium analysis and enable quantitation with greater temporal resolution than would be possible with an equilibrium sensor. We first derived a state space model of our nanoswitch-based sensor to study the equilibrium and kinetic behavior and evaluate the force-induced partial reset and single-molecule subsetting techniques. These modeling results indicated that MASCS should be capable of achieving picomolar sensitivity, with specific sensor performance depending strongly on the properties of the incorporated nanoswitch receptor. We then experimentally demonstrated mechanical actuation for partial resetting and single-molecule subsetting of a nanoswitch-based single-molecule sensor using platelet-derived growth factor (PDGF)-BB as a target, with results that are consistent with the predictions of our model. Lastly, we demonstrate continuous sensing (with intermittent sensor resetting) of sub-picomolar concentrations of PDGF-BB with 30-min sensing windows over more than nine hours. We believe that MASCS offers a promising and potentially generalizable approach for the monitoring of low-abundance biomarkers for a range of important diseases with physiologically relevant time resolution and sensitivity.

## RESULTS

### Sensor design

The MASCS system uses bivalent synthetic receptors adapted from the nanoswitch platform originally developed by the Wong Lab (28,29). In this construct design, two affinity reagents—or ‘paratopes’—are incorporated at different locations in a long, nicked double-stranded DNA scaffold. The nanoswitch platform has high specificity and very high effective affinity—typically far higher than the individual paratopes, due to their close proximity within the construct—and is well suited for sensitive detection of low-abundance analytes. The nanoswitches are then linked to a passivated glass surface at one end, with the other end attached to a 1-µm-diameter bead. MASCS employs a population of ~1,000 bead-linked nanoswitches within a flow chamber that are then imaged with a brightfield microscope (**Figure 1a**). The fluidic chamber is connected to a syringe pump, which is used to inject sample into the chamber for intermittent detection and to achieve mechanical actuation of the nanoswitches through flow-induced drag forces on the linked bead for readout and partial reset. When the two paratopes bind to different epitopes of a single target molecule, the nanoswitch takes on a looped ‘closed’ conformation. This conformation can be differentiated from ‘open’ conformations by recording the position of the tethered bead under a tensioning force generated by fluidic flow within the MASCS chamber as a proxy for nanoswitch length. By tracking individual beads, we can thereby resolve individual nanoswitch receptors, achieving high sensitivity and resistance to the drift encountered in ensemble readouts due to receptor loss over time. As an initial demonstration, we constructed a PDGF-BB-specific nanoswitch using two copies of a previously-reported PDGF aptamer (30); this design is effective for multisite binding, as PDGF-BB is a homodimer. The size of the nanoswitch loop depends on the spacing between the paratopes, and we chose a spacing between our paratopes corresponding to ~200 nm separation, corresponding to the minimum standard separation employed in prior nanoswitch studies (28). Although we employed aptamers here, it should be noted that this approach should also be broadly compatible with nanoswitch designs that employ antibodies as paratopes (29).

**Figure 1:**
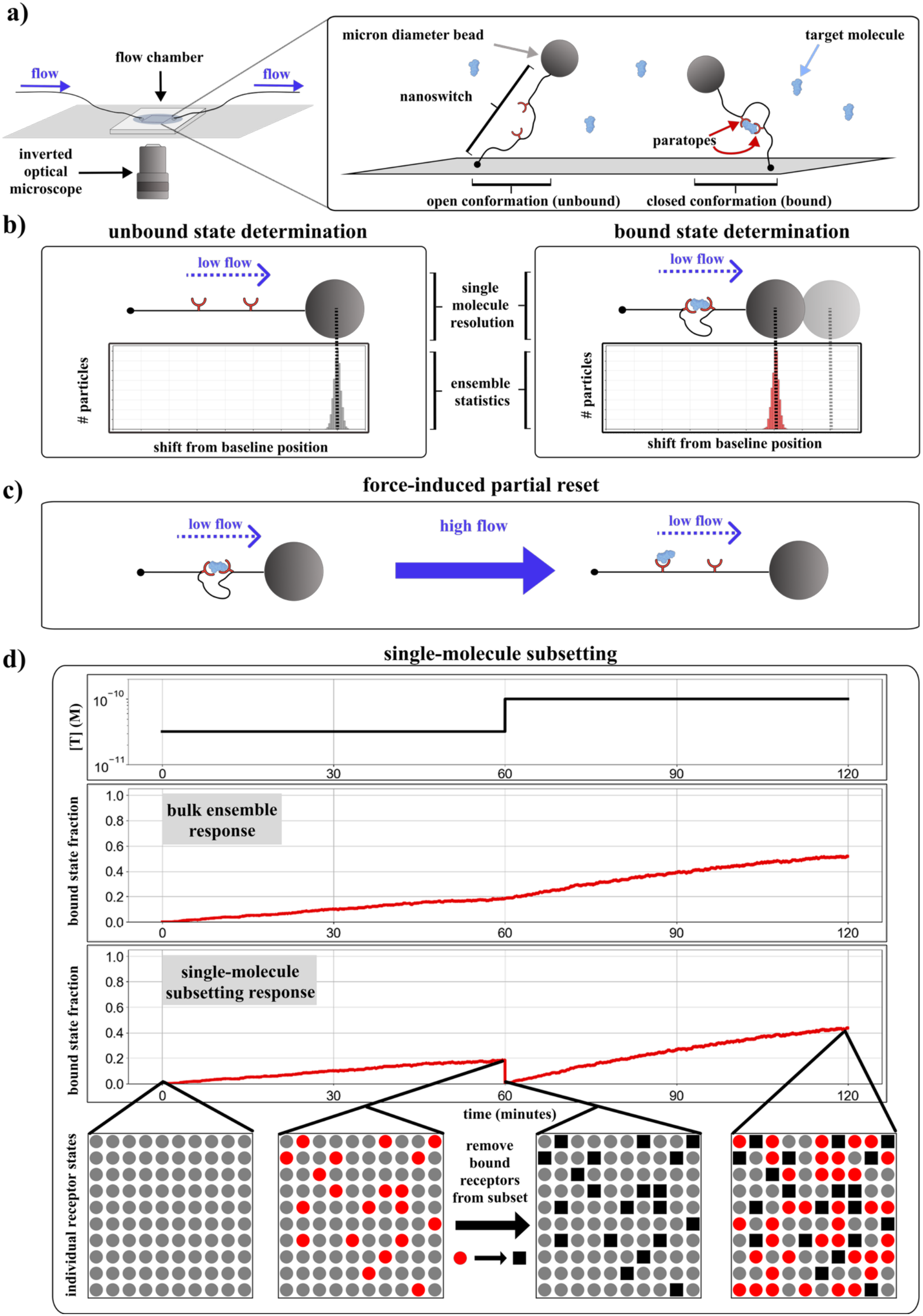
MASCS overview. **a)** Sensor schematic. Nanoswitch constructs are covalently attached to the surface of a glass slide and tethered to a 1-micron-diameter bead at their distal end. Nanoswitches are constructed with two binding paratopes at different locations along the nanoswitch backbone. Nanoswitches transition to a ‘closed’ conformation when both paratopes bind a target molecule. Thousands of nanoswitch constructs are assembled in a fluidic chamber and imaged with a brightfield microscope for sensor readout. **b)** Determination of nanoswitch state. Nanoswitches are tensioned under low flow speed, and the position of the linked bead is tracked. The position of the bead relative to an initial baseline position is used to determine nanoswitch state. In the unbound state, the bead position in the direction of flow remains essentially unchanged relative to the baseline position. In the bound state, the position of the bead in the direction of flow shifts by a distance equal to the length of the loop formed in the closed state (~200 nm). Measurements of individual beads enable single-molecule resolution, and hundreds to thousands of beads can be recorded simultaneously to generate ensemble statistics to infer target concentration. **c)** Force-induced partial reset of the nanoswitch receptor. Increased fluidic flow generates a drag force on the bead that tensions the nanoswitch constructs and leads to the dissociation of one paratope-target bond. This reset is partial as the other paratope-target bond remains intact. **d)** Single-molecule subsetting approach for robust pre-equilibrium sensing. For a step target concentration profile (top plot), the rate of sensor equilibration at low target concentrations is slower than the duration of the sensing window (1 hour). In this case, the bulk sensor response from all recorded beads does not equilibrate and the initial fraction bound of the sensor is different for each window (middle plot), complicating pre-equilibrium approaches to quantification based on initial rate. Single-molecule resolution enables single-molecule subsetting (bottom plot), in which nanoswitch receptors that are unbound (gray circles) at the start of a new sensing window can be subsetted from the entire receptor population. Bound nanoswitch receptors (red circles) can be excluded from the current subset (black square). Subsetting allows for sensor response for each sensing window to begin from the same initial nanoswitch fraction bound (*i.e.*, zero) simplifying pre-equilibrium analysis.

MASCS can determine the state of individual nanoswitch receptors, conferring benefits including higher sensitivity and greater precision. This is achieved by tracking the positions of nanoswitch-tethered beads in the flow chamber when the constructs are subjected to tension by drag forces applied to the beads during fluidic flow. Pumped flow is cycled in three-minute intervals during sensing windows where flow is turned on for position recording (~18 s) and then turned off for the remaining period. Initial baseline positions are taken from a recording of bead position under flow prior to injection of target into the flow chamber. At subsequent timepoints, changes in a bead’s position along the axis of flow by a distance corresponding to the length of the nanoswitch loop indicate that that nanoswitch has bound the target and is in a closed conformation (**Figure 1b**). This sensor design also allows us to implement a force-induced partial reset, which prevents saturation of high-affinity nanoswitch receptors over time. To achieve this, we apply sustained pumped flow over tens of minutes to generate a sustained drag force on the linked beads. As described by the Bell-Evans model (31), force exponentially increases the rate of target-paratope bond dissociation; thus, flow-generated drag force can be used to accelerate target dissociation and disruption of the closed conformation state (**Figure 1c**). This is only a partial reset, as the target molecule will generally remain bound to the other paratope. However, the tensioning drag force also prevents ‘open’ switches with a target bound to one paratope from returning to the closed conformation. Thus, if flow is sustained following the accelerated dissociation from the closed conformation, the target will dissociate from the remaining bound paratope in accordance with that paratope’s dissociation rate—typically on the order of minutes. These effects are essential for avoiding eventual receptor and sensor signal saturation given the high effective affinity of the nanoswitch construct.

Finally, we employ a method known as single-molecule subsetting for sensor data analysis, which is enabled by the single-molecule resolution provided by MASCS (**Figure 1d**). Subsetting enables simple pre-equilibrium analysis by selectively monitoring the population of receptors that are uniformly in an open conformation at the start of each sensing window. The open conformation is a reliable proxy for nanoswitches with both paratopes unbound, as the lifetime of nanoswitches with a single paratope bound is exceedingly short (*i.e.,* seconds) in the absence of tensioning force. At the start of each window, we therefore exclude all nanoswitches in the closed conformation from analysis in the subsequent sensing window, similar to a previously reported pre-equilibrium strategy with irreversible particle binding in a BPM sensor (32). Thus, for sensing windows with identical target concentrations, the kinetic response of the open subset should be nearly identical, and a simple fit of kinetic response can be used to robustly infer target concentration. Our approach contrasts with ensemble readouts in that the kinetic response sensing windows for such methods typically vary at identical target concentrations if the initial fractions bound are not identical.

### MASCS state space modeling

To evaluate the feasibility of MASCS for low-abundance molecular monitoring, we developed a state space model of a mechanically actuated bivalent nanoswitch receptor. Our model has five different accessible states: ‘fully unbound’ (state A) with both paratopes unbound, ‘singly bound’ at just the first (state B1) or second (state B2) paratope, ‘closed’ (state C) with both paratopes bound to the same target molecule, and ‘doubly bound’ (state D) to two different target molecules. Accessible transitions and the rate of transitions between these states differ between the unforced mode (**Figure 2a**), when no mechanical force is applied, and the forced mode (**Figure 2b**), where the construct is under tension from fluidic flow. The behavior of the nanoswitch model is governed by the properties of the individual paratopes, the location of the paratopes within the nanoswitch construct, and the concentration of the target molecule in the sample solution. The salient parameters involved in switch behavior are the affinities and kinetic rate constants of the individual paratopes 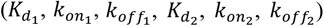 and the effective target concentration (*C_eff_*) experienced by the unbound paratope once the other paratope has bound a target molecule, holding it in relative proximity to the unbound paratope. Notably, nanoswitches with fully unbound, singly bound, and doubly bound states (A, B1, B2, and D) all have ‘open’ conformations and are indistinguishable with our experimental apparatus, but nanoswitches in the closed state (C) can be reliably distinguished from these other states as described in the previous section. Thus, the fraction of nanoswitches observed in the closed state function as the signaling state, and the nanoswitch receptor occupancy of the closed state under different conditions determines the performance of our sensor.

**Figure 2:**
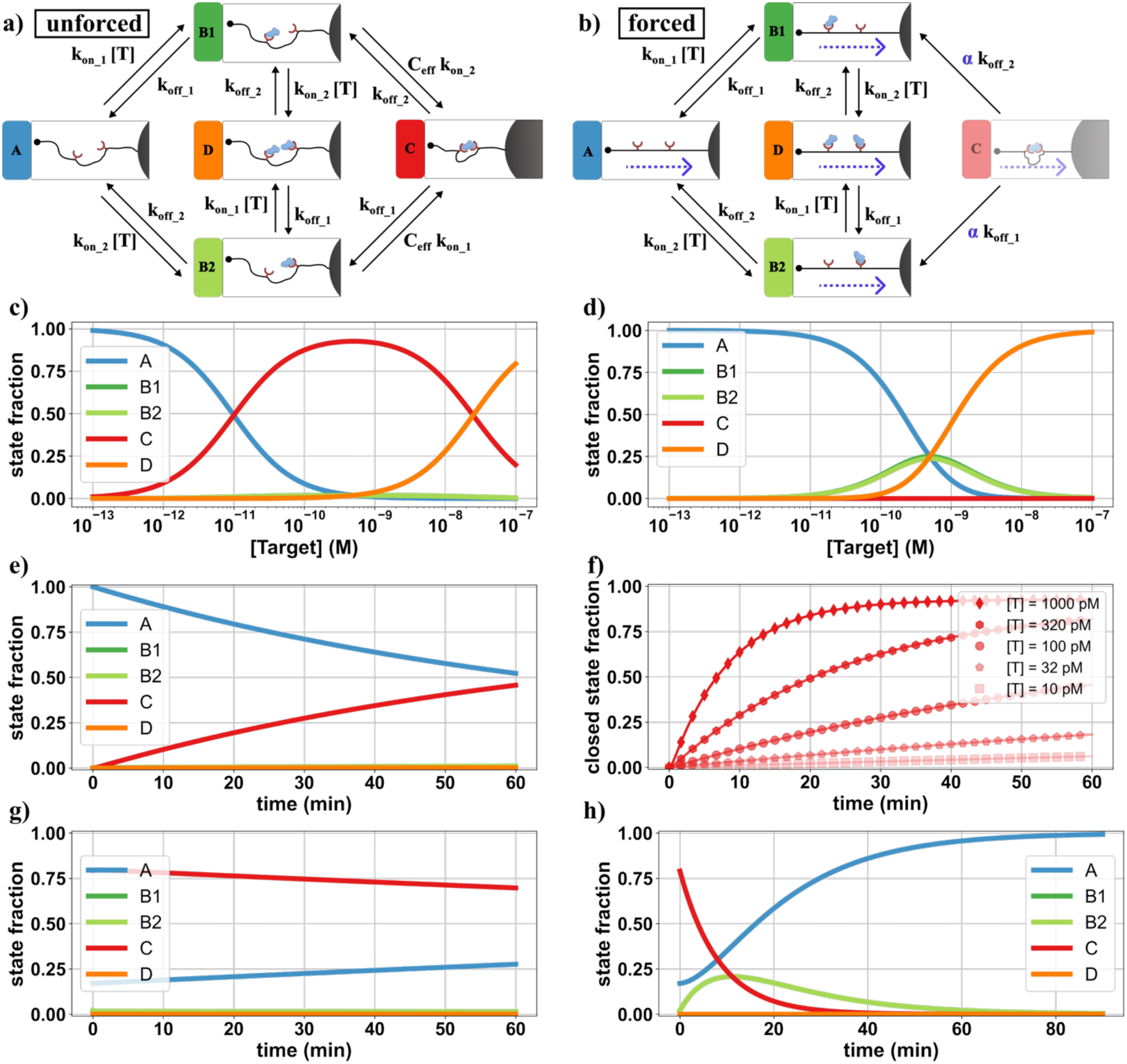
State space modeling of MASCS. For all simulations, 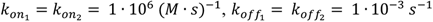, and *C_eff_* = 50 · 10^−9^ *M* (and implicitly, 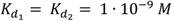). **a)** State space diagram for the nanoswitch system operating in the absence of flow force with state transitions shown. **b)** An equivalent diagram of the system with flow force applied. Factor *α* denotes the acceleration in dissociation rate from the closed state to singly-bound states under force. **c)** Simulated equilibrium state fractions versus target concentration for nanoswitches in the unforced mode. **d)** Simulated equilibrium state fractions versus target concentration for nanoswitches in the forced mode. **e)** Linear dynamical system (LDS) simulation of nanoswitch association behavior with [*T*] = 100 *pM* and all nanoswitches in the fully unbound state at t = 0. **f)** LDS simulation of nanoswitch association for different target concentrations in the unforced mode. **g)** LDS simulation of nanoswitch dissociation ([*T*] = 0) in the unforced mode. **h)** LDS simulation of nanoswitch dissociation in the forced mode with *α* = 1.

To gauge the maximum sensor responses possible with MASCS, we first studied equilibrium behavior. For all simulations, we utilized parameter values of 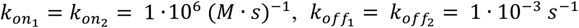 (implicitly 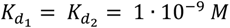), and *C_eff_* = 50 · 10^−9^ *M* as a conservative estimate for our paratope spacing in the nanoswitch construct from previous work (28). Briefly, in equilibrium in the absence of flow-induced tensioning force, the fraction of nanoswitches in the closed state exhibits a hook effect, as expected for a bivalent receptor. Notably, the rising response range of the closed state fraction, which is useful for low-abundance analyte monitoring and begins at low pM concentrations, is far lower than the *K_d_* of 1 nM for individual paratopes. This demonstrates the extremely high effective affinity of the bivalent nanoswitch receptor (**Figure 2c**). When subjected to simulated flow force, no nanoswitches were in the closed state regardless of target concentration (**Figure 2d**). Further discussion of the equilibrium behavior of MASCS and our methods for simulation can be found in **SI Note 1**, **SI Figure 1** and **SI Figure 2**.

Understanding the pre-equilibrium kinetic behavior of MASCS is essential for low-abundance monitoring contexts, where long equilibration times challenge equilibrium-based quantification. To assess this behavior, we simulated the kinetic association behavior of MASCS with a linear dynamical systems approach (**SI Note 2**, **SI Figure 3**). For a population of nanoswitches initially in a fully unbound state when [*T*] ≪ *C_eff_*, the kinetic response in the unforced mode strongly resembles a two-state system with fully unbound and closed states. MASCS exhibits first-order kinetics with monoexponential behavior in this case, and the occupancy of singly- and doubly-bound states is low (**Figure 2e**). This mimics the kinetic behavior of a monovalent receptor with bound and unbound states, and these ‘quasi-two-state kinetics’ can be understood through analysis of the state space transitions (**SI Note 3, SI Figure 4**). Across different target concentrations, we see that the fraction of nanoswitches in the closed state over time exhibits concentration-dependent kinetics (**Figure 2f**) that are well fit by first-order kinetics (**SI Figure 4**). Importantly, this suggests that fitting the rate of change or rate constant of the closed-state fraction for a population of nanoswitches that is initially fully unbound (as is enabled by single-molecule subsetting) offers a simple strategy for inferring target concentration via pre-equilibrium quantification. It should be noted that this kinetic behavior is more complex and no longer monoexponential when the initial ensemble of nanoswitches includes nanoswitches in singly-bound states (**SI Figure 5, SI Note 4**).

To study the benefits of our force-induced partial reset mechanism, we used our model to look at the kinetic dissociation behavior of MASCS. In the unforced mode with [*T*] = 0 *M*, the decrease in the closed-state fraction is exceedingly slow, with only a minimal reduction after an hour (**Figure 2g**). In the forced mode, however, we observe a far faster decrease in the closed-state fraction under otherwise identical conditions (**Figure 2h**). Notably, we observe that a distinct subpopulation of singly-bound states exists transiently in the forced mode, which would quickly return to the closed state in the absence of flow force. The decay of these singly-bound states and associated rise in fully unbound states is critical for force-induced partial reset to succeed. We would like to note that the increased dissociation rate in the closed state under force, which is proportional to the magnitude of the force and represented as *α* (**Figure 2b**), is of secondary importance in this reset. Far more important is the tensioning of the nanoswitch in the forced mode, which prevents singly-bound states from transitioning to the closed state (**SI Figure 6**). Additional analysis of force-induced partial reset can be found in **SI Note 5** and **SI Figure 7**. Altogether, our simulations suggest that force-induced partial reset can accelerate the transition of closed-state nanoswitches to a fully-unbound state, preventing saturation of high-affinity, slow off-rate receptors over time.

Lastly, to evaluate the utility of single-molecule subsetting for simplified pre-equilibrium analysis, we simulated MASCS with a stochastic single-molecule method. We utilized a modified Gillespie algorithm (33,34) with uniform time-step to simulate the behavior of 1,000 nanoswitches in response to a time-varying stepped-target-concentration profile between 10 pM and 320 pM (**Figure 3a**). The fraction of closed-state nanoswitches accumulates over time at a rate proportional to the target concentration, and steps in the target concentration profile with identical concentrations typically do not resemble one another because of different initial fractions bound (**Figure 3b**). Such behavior complicates pre-equilibrium analysis in sensors with ensemble readouts, particularly when there is not a well-characterized and consistent relationship between sensor signal and receptor fraction bound. However, the single-molecule resolution of MASCS enables single-molecule subsetting (**Figure 3c**). We subsetted on nanoswitches in the fully-unbound state at a single time-point at the start of each target concentration step. In actual experiments, subsetting based on open conformations will also include singly- and doubly-bound states, but subsetting across multiple time-points based on open conformation is nevertheless a good proxy for nanoswitches in state A (**SI Figure 8, SI Note 6**). Single-molecule subsetting results in increased closed-state fraction traces for all target concentrations at a rate proportional to the target concentration. Importantly, steps with identical target concentrations now yield consistent responses, deviating only from stochastic noise at the single-molecule level, as shown by the fitted kinetic rates in **SI Table 1**. Lastly, we observe that a periodic force-induced partial reset increases the number of fully-unbound nanoswitches for analysis via single-molecule subsetting (**Figure 3d**), mitigating receptor saturation over time. The rebound in the closed-state fraction at the end of this period is caused by nanoswitches in singly-bound states quickly transitioning to the closed state upon returning to the unforced mode. The results of our stochastic single-molecule simulation indicate that single-molecule subsetting in MASCS produces consistent kinetic responses, enabling simplified pre-equilibrium target quantification. We further discuss MASCS modeling and design principles for nanoswitch paratope selection in **SI Note 7**.

**Figure 3:**
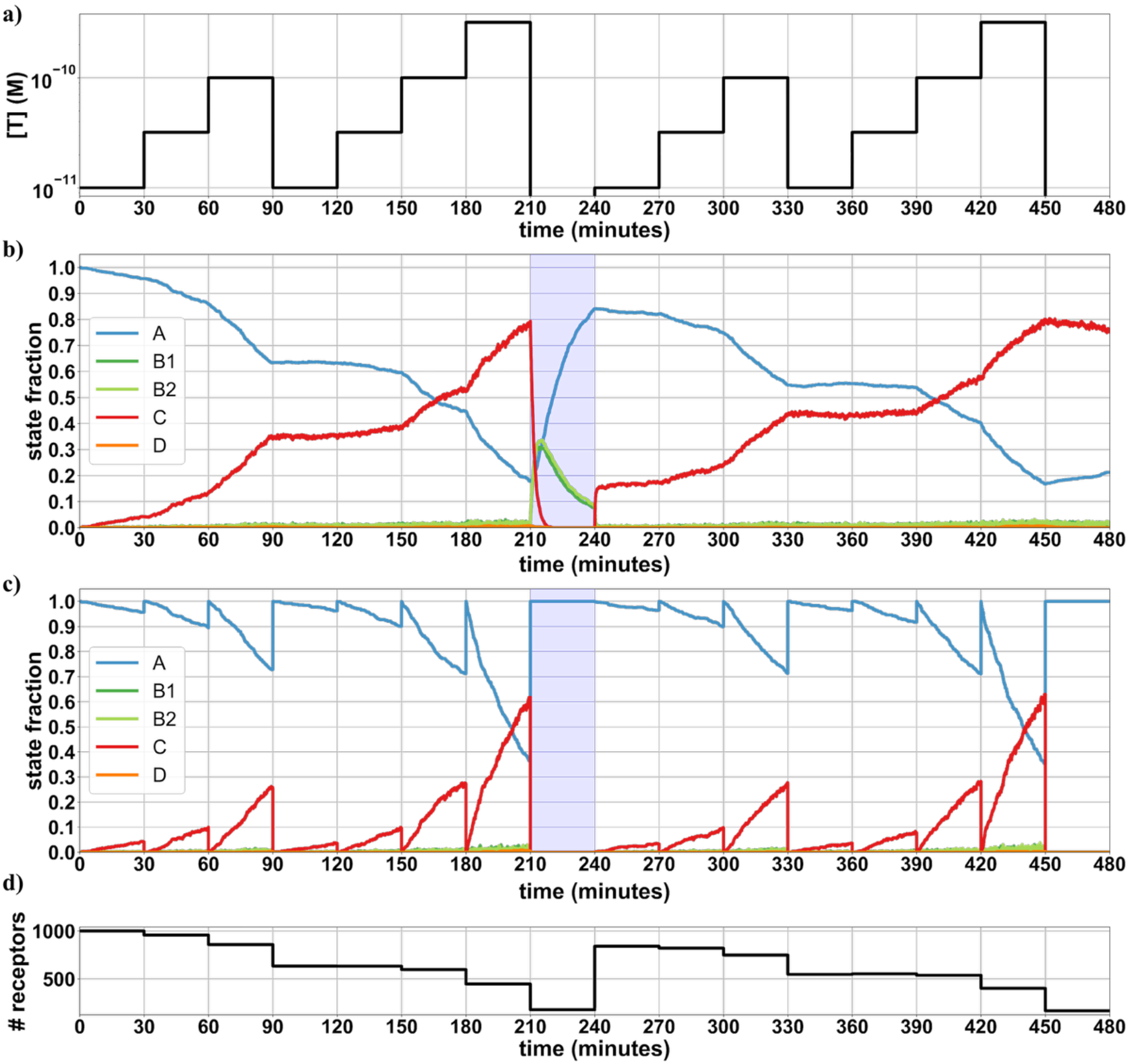
Simulation of MASCS behavior and single-molecule subsetting using a single-molecule stochastic simulation. **a)** Time-varying stepped target concentration profile for intermittent sensing of a picomolar-concentration target. **b)** State fractions for 1,000 nanoswitches over time in response to changing target concentrations. **c)** State fractions of nanoswitch response with subsetting of receptors in the fully-unbound state at the start of each sensing window. Fitted kinetic rates for each sensing window are displayed in **SI Table 1**. Shaded blue region in **b** and **c** denotes period of force-induced partial reset. **d)** The number of nanoswitch receptors included in the subsets plotted in **c**.

### Validation of MASCS for sub-picomolar intermittent monitoring

Finally, we experimentally demonstrated that MASCS could achieve continuous monitoring of low-abundance molecular analytes as predicted by our modeling work. We first validated that we could observe a binding-induced conformational change with our surface-bound, bead-tethered nanoswitches. As noted above, we used a previously reported PDGF-BB aptamer (30) with a reported *K_d_* of 129 pM and *k_on_* of 1.2 · 10^7^ *M*^−1^ *s*^−1^ as our nanoswitch paratopes. We would like to note that the state space model for a homodimer target (**SI Figure 9**) differs slightly from the model assessed above, with two-fold faster association from the fully unbound state to singly bound states. After assembling the MASCS flow-chamber apparatus (**SI Figure 10**), we recorded the position of beads under low fluidic flow (50 µL/min) on an inverted optical microscope to establish a baseline location for the bead under tension. The bead location was designated as the center of a fitted two-dimensional Gaussian. After 20 min, we again recorded bead location under low flow. After correcting for sample drift, we plotted the shift in bead position from the baseline video to the post-target video and confirmed that the shift of beads from the baseline position remains a single peak centered around zero (**Figure 4a**). Next, we injected 3.2 pM PDGF-BB and recorded the bead position under low fluidic flow after a 30-min incubation and plotted the shift in bead position relative to baseline (**Figure 4b**). As expected, we saw an approximately 180-nm shift from baseline in the opposite direction of flow for a fraction of beads, indicating the shortening associated with nanoswitches transitioning into the closed state. We also observed a fraction of unshifted beads that remained in the open conformation. **Figure 4c and d** show representative cropped images from the recordings used to generate the histograms in **Figure 4a and b**, respectively, with state and conformation information overlaid. Thus, we confirmed the ability to distinguish nanoswitches in the closed state from those with open conformations, demonstrating single-molecule resolution.

**Figure 4:**
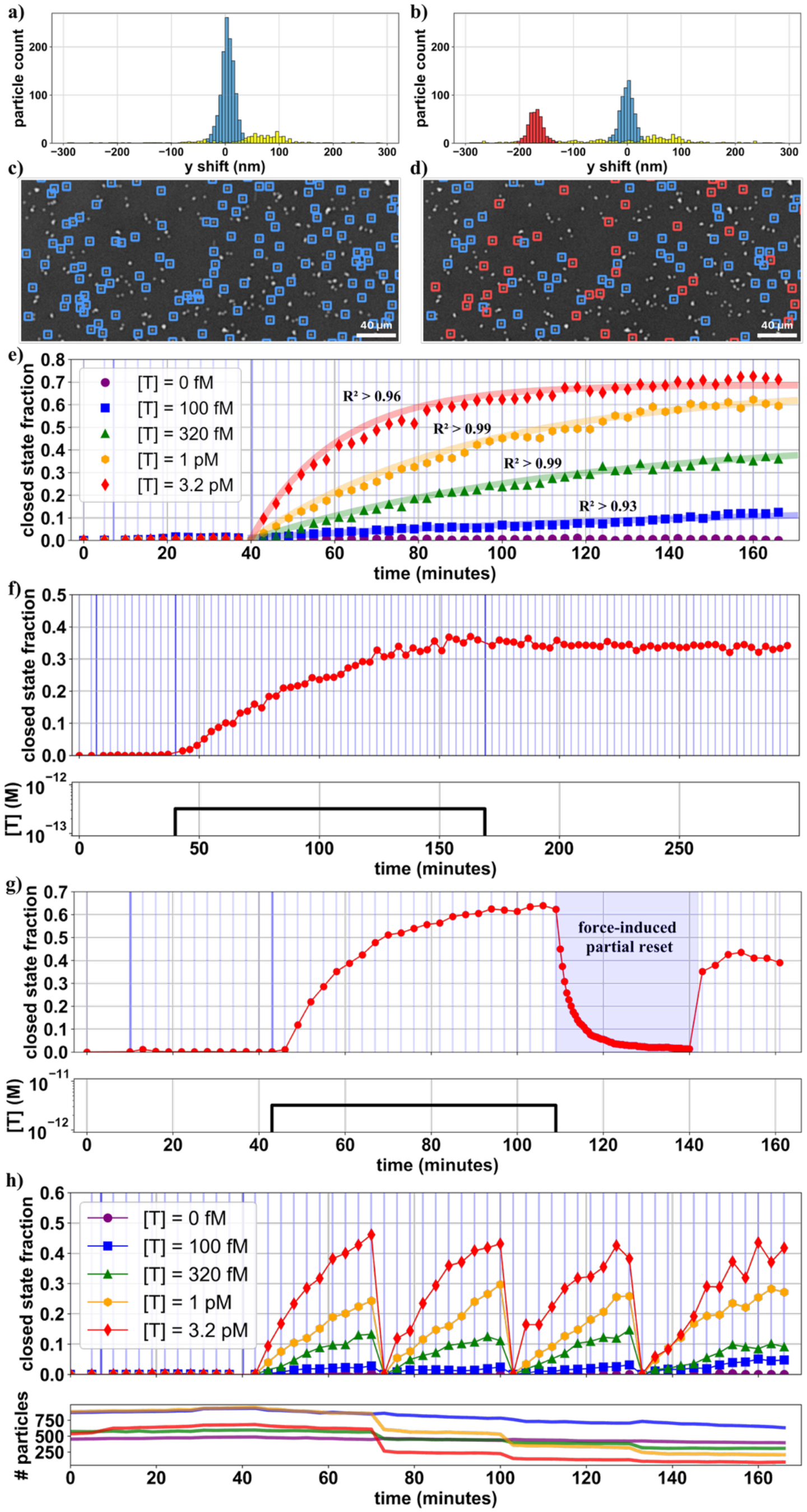
Experimental validation and characterization of MASCS. **a)** Histogram of particle y-axis position shift relative to initial position 20 min after calibration in blank buffer. Based on this shift and other features (see **Methods**), we identified unbound nanoswitches (blue), bound closed-state nanoswitches (red), and nanoswitches of undetermined state (yellow). **b)** Histogram of particle y-axis position shift relative to initial position after 30 min incubation with 3.2 pM PDGF-BB in buffer. **c, d)** Representative cropped images from video used to compute histograms in panels **a** and **b**, respectively. Red boxes denote closed-conformation nanoswitches, blue boxes denote open-conformation nanoswitches. **e)** MASCS association behavior for PDGF-BB concentrations ranging from 100 fM to 3.2 pM with fits to first-order kinetics overlaid after target injection at 40 min. Blue vertical lines denote intervals of flow for recording and sample injection. **f)** MASCS dissociation behavior following incubation with 320 fM PDGF-BB for 2 h. Lower subplot shows target concentration over time. Blue vertical lines denote intervals of flow for recording and sample injection. **g)** Force-induced partial reset of MASCS over 30 minutes following incubation with 3.2 pM PDGF-BB. Blue lines denote periods of flow for recording, shaded blue region shows period of flow-induced partial reset. Lower subplot shows target concentration over time. **h)** Single-molecule subsetting as applied to the association data from **e**, using a shared, fixed correction value for non-binding nanoswitch constructs (see **Methods**). Lower plot shows the number of identified particles used in the current subset for fraction-bound calculation.

Next, to assess the kinetic association behavior of MASCS, we characterized the dynamic response of the nanoswitches to a range of target concentrations (**Figure 4e**). As expected, we observed clearly distinguishable increasing rates of association at increasing target concentrations. This suggests that the sensor response during a short window prior to equilibration can be used to infer target concentration based on accumulation of closed state nanoswitches over time. We would like to note that the magnitude of association observed here implies 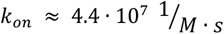 for the aptamer paratopes based on the state space model for a homodimer target (**SI Figure 9, SI Figure 11**). This exceeds previously reported values of *k_on_* for this aptamer (30). We hypothesize that the low density of receptors on the sensor surface minimizes depletion-layer mass-transport effects that may hinder accurate kinetic measurements of this ‘fast’ aptamer in traditional bulk characterization assays such as biolayer interferometry, leading to a faster observed on-rate.

We next demonstrated the slow dissociation behavior of our nanoswitches, and showed that force-induced partial reset can overcome slow off-rate kinetics and prevent receptor saturation. We assessed dissociation behavior of nanoswitches during a buffer wash after a 2 hr incubation with 1 pM PDGF-BB, and observed a very slow decay in the closed-state fraction (**Figure 4f**), in keeping with our modeling-based predictions (**Figure 2g**). To test the effects of force-induced partial reset, we injected 3.2 pM PDGF-BB into the MASCS chamber and incubated for ~1 hr to generate closed-state nanoswitches (**Figure 4g**). We then injected a constant flow (50 µL/min) of buffer for 30 min, and observed an exponential decrease in the fraction of closed state nanoswitches, consistent with accelerated target-paratope dissociation under force. When we turned off the flow, the fraction of closed-state nanoswitches returned to approximately half the value measured before partial reset. This rebound is caused by nanoswitches that transition to singly-bound states by the end of partial reset and then rapidly revert to the closed state once the flow is turned off, as predicted by modeling (**Figure 3c**). Higher flow rates (500 µL/min) can be used to generate larger drag forces and increase the rate of dissociation from the closed-state to a singly-bound state (**SI Figure 12**).

We also demonstrated that we can employ single-molecule subsetting to achieve consistent kinetic responses with MASCS for pre-equilibrium analysis. Using the sensor responses from **Figure 4e**, we subsetted every 30 min on particles that were identified in the open conformation in the two final position recordings of the prior sensing window and the first position recording of the current sensing window. We observed a consistent kinetic response for each 30-min window (**Figure 4h**) that could be used to generate a calibration curve for MASCS (**SI Figure 11**). As previously noted, subsetting on open conformations includes nanoswitches in singly- and doubly-bound states in addition to the unbound state, but subsetting on multiple position recordings can serve as a good proxy to identify fully-unbound nanoswitches under certain conditions (**SI Note 6**). We also noted greater variance in the closed-state fraction as the size of the subset decreased over time and stochastic noise and state-determination errors become more significant.

Finally, we demonstrated intermittent detection of sub-picomolar concentrations of PDGF-BB with MASCS. We utilized a time-varying stepped target concentration profile with five 33-min steps of 0, 50, 100, 200 and 500 fM PDGF-BB as sensing windows followed by a 30 min force-induced partial reset. We repeated this cycle of sensing and reset three times over nearly 10 h (**Figure 5a**). In the bulk response of all identified nanoswitch receptors (**Figure 5b**), the bound-state fraction increased over time, but we prevented saturation via force-induced partial reset. We analyzed the subsetted response based on particles that were in open conformations during the final two recordings of the previous sensing window and the first recording of the current sensing window (**Figure 5c**). We observed that the combination of force-induced partial reset and single-molecule subsetting enabled a consistent concentration-dependent response across cycle replicates over nearly 10 h (**SI Figure 13**). We also observed a slow decay in the number of particles identified over time (**Figure 5d**) due to nonspecific binding of nanoswitch-linked beads leading to receptor loss.

**Figure 5:**
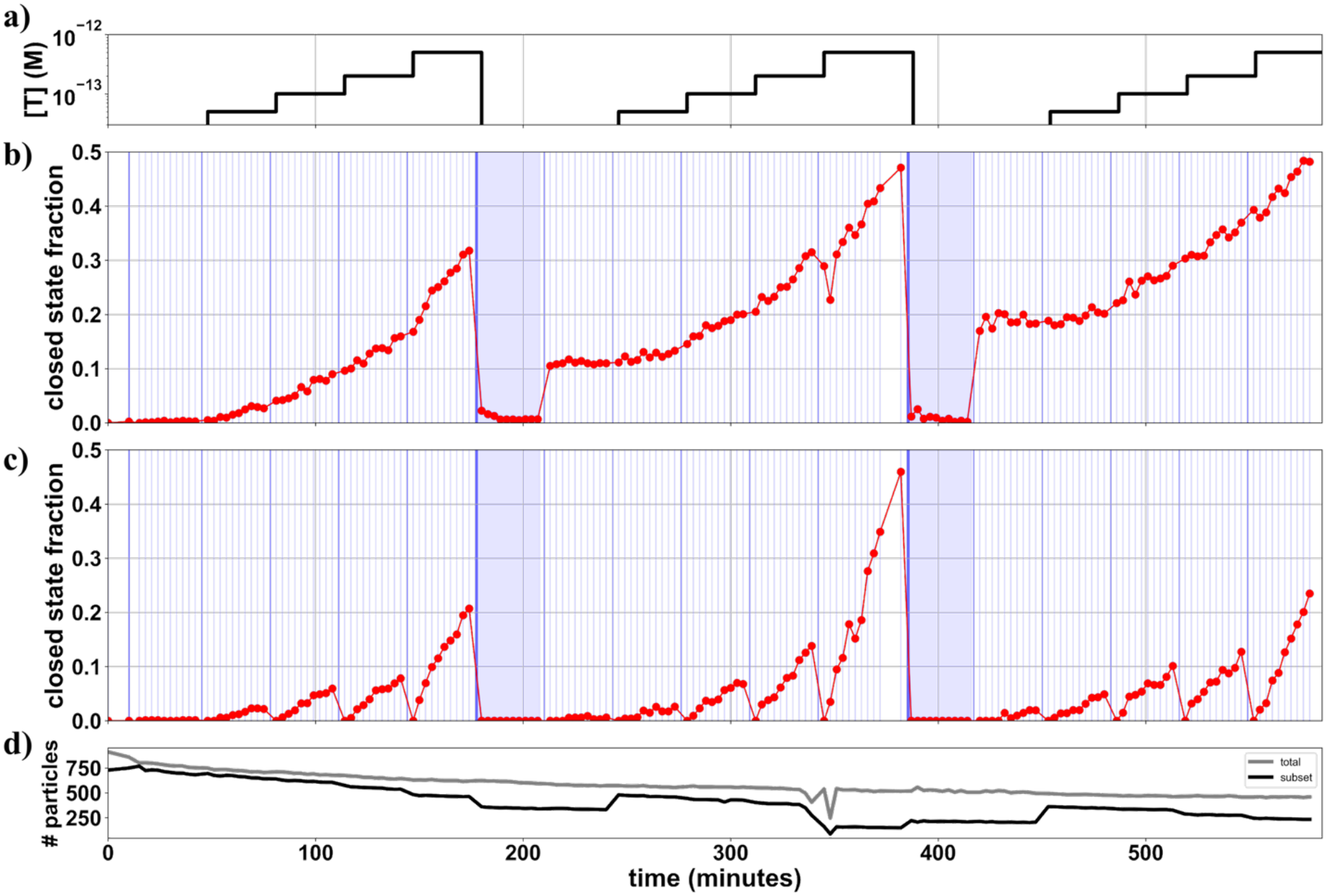
Continuous detection of PDGF-BB with MASCS. **a)** Stepped target concentration profile in buffer with steps of 0, 50, 100, 200, and 500 fM and a force-induced partial reset step. **b)** Ensemble response of all identified nanoswitches. Blue vertical regions denote intervals of flow for readout, sample injection, and force-induced partial reset. Opacity of blue regions denote injection speed (50 µL/min for readout, 300 µL/min for sample injection, 500 µL/min for first minute of reset and 50 µL/min for remainder of reset). **c)** Subsetted response based on receptors identified in open conformations in the final two recordings of the previous sensing window and the first recording of the current window. Please note that the second 500 fM sensing window is 10 min longer, which resulted in additional signal accumulation compared to the other sensing windows. Additionally, the subsetted time points for this window include a recording with a disruption in flow, leading to poor state identification, which compromise the subset response. **d)** Total number of identified particles (black) and number of identified particles included in subsetted analysis (gray).

## DISCUSSION

The MASCS platform offers a strategy for intermittent monitoring of low-abundance molecular biomarkers that have proven difficult to measure with conventional continuous affinity-based sensors. MASCS utilizes bivalent nanoswitch receptors with high effective affinity that are tethered to a micron-scale bead to achieve single-molecule resolution of the binding state of individual nanoswitch receptors. This architecture also enables force-induced partial reset, where we apply a fluid flow-based force to the nanoswitch via the linked bead to accelerate the dissociation of one of the paratopes from the target, thereby avoiding saturation of high-affinity nanoswitch receptors. In addition, the single-molecule resolution afforded by MASCS enables us to perform single-molecule subsetting, simplifying pre-equilibrium quantification by allowing us to selectively analyze the kinetic behavior of a subset of individual nanoswitches based on their initial unbound state. We have developed a comprehensive state-space modeling framework for MASCS that relates the kinetic rate constants of the incorporated paratopes and properties of the nanoswitch construct to the sensor’s equilibrium and kinetic behavior. This same framework can be used to predict the feasibility of generalizing MASCS to other molecular biomarkers based on the kinetic rate-constants of available paratopes (**SI Note 7**). Finally, we demonstrated intermittent monitoring of PDGF-BB at picomolar and sub-picomolar concentrations over long timespans (>9 hours). These preliminary results—along with the inherent modularity of the nanoswitch platform—suggest that MASCS could offer a generalizable strategy for monitoring other clinically-relevant low-abundance biomarkers.

Having provided the present proof of concept, we see numerous opportunities to further improve the performance of the MASCS platform. First, to adapt MASCS for other target biomarkers, antibody pairs from ELISAs could be utilized as nanoswitch paratopes, as reported previously^29^. We note, however, that most antibodies do not exhibit the exceptional on-rate kinetics and affinity of the PDGF-BB aptamers utilized in this work, which would likely shift the response range of the sensor from sub- and low-picomolar to low- and mid-picomolar concentrations (**SI Figure 14, SI Note 7**). We also envision increasing the number of recorded nanoswitch-linked beads, which would reduce the stochastic noise of the system, enabling improved detection of lower target concentrations at shorter timescales. Critically, this would help address the sensitivity concerns of lower affinity, lower on-rate antibody paratopes, potentially enabling sub-picomolar sensitivity for other biomarkers. The population of recorded nanoswitch-linked beads could be increased by using a lower-magnification objective to increase the field of view, optimizing the surface chemistry employed in the assembly process to achieve closer packing of beads, or recording serially from multiple locations in the sensor chamber. We could also improve kinetic analysis by replacing flow-based actuation for the readout with electromagnetic actuation, as MASCS already utilizes superparamagnetic beads. This would enable more frequent interrogation of nanoswitch states. In conclusion, MASCS provides a strategy to achieve low-abundance continuous molecular monitoring at intermittent intervals, and with further refinement, we believe our platform has the potential to address many of the challenges posed by the affinity-kinetics trade-off that have historically impeded continuous monitoring of scarce biomarkers.

## MATERIALS AND METHODS

### Reagents and Materials

Oligonucleotides for nanoswitch assembly were ordered from Integrated DNA Technologies (IDT) as per previous work (28). All 109 60-mer backbone oligos were ordered with standard desalting purification at 25-nmol scale and pooled in equimolar proportion by IDT via custom order request. Variable region oligos 2, 3, 6, 7, 8, 9, 10, and 11 were ordered from IDT with standard desalting at 100-nmol scale. Variable region oligo 1 was ordered with a 5’ amine at 100-nmol scale with HPLC purification. Variable region oligo 4, which incorporated the PDGF-BB aptamer sequence at its 3’ end as the first paratope, was ordered at 250-nmol scale with PAGE purification. Variable region oligo 5, which incorporated the PDGF-BB aptamer sequence at its 5’ end as the second paratope, was ordered at 250-nmol scale with PAGE purification. Variable region oligo 12 was ordered with a 3’ biotin at 100-nmol scale with standard desalting purification. Sequences for variable region oligos 1, 4, 5, and 12 can be found in **Supplementary Information**. All other sequences can be found in previous work (28). PCR tubes were purchased from Eppendorf (951010022). NHS-Azide was purchased from Thermo Fisher Scientific (88902). M13mp18 ssDNA plasmid (N4040S), BtsCI restriction enzyme (R0647S), 1 kb Plus DNA Ladder (N0550S), and NEBuffer 2 (B7002S) were purchased from New England Biolabs. The BtsCI cut site complement oligo was purchased from IDT at 100-nmol scale with standard desalting purification. Microspin S-400 HR columns were purchased from Cytiva (27514001). Triethylammonium acetate (TEAA) was ordered from Glen Research (60-4110-52). Protein LoBind Tubes were purchased from Eppendorf (022431081). NHS-PEG4-DBCO (764019) and 2-proponal (190764) were purchased from Sigma. 5 kDa mPEG-SVA and 2 kDa MPEG-biotin (MPEGBIOTIN20001GR) were purchased from Laysan Bio (MPEGSVA50001G). Vectabond reagent (101098-506), C1 streptavidin DynaBeads (65001), acetonitrile (ACN; A996-4), staining jars (08816), glass microscope slides (125441), 2-proponal (190764), dimethyl sulfoxide (DMSO, D12345), 7.5% w/v sodium bicarbonate solution (25080094), and Acetone Optima (A929-4) were purchased from Thermo Fisher Scientific. Custom flow chambers (43018C) and tubing connectors (460003) were purchased from Grace Biolabs. Tygon tubing with 0.2” inner diameter was purchased from Saint Gobain (AAD04103). Metal tubes to couple tubing to connectors were purchased from New England Small Tube Corporation (NE-1300-01). 5 mL syringes were purchased from Becton Dickenson (309647). Luers were purchased from Grainger (5FVJ3). Recombinant albumin was purchased from New England Biolabs (B9200S). Nucleic acid blocking reagent was purchased from Roche (74632200). C1 streptavidin dynabeads (65001) were purchased from Thermo Fisher Scientific. 2 kDa MPEG-biotin was purchased from Laysan Bio (MPEGBIOTIN20001GR). Recombinant human PDGF-BB protein was purchased from R&D Systems (220BB050).

### Instrumentation

Plasmid linearization and thermal annealing of nanoswitches were conducted using an Eppendorf Mastercycler 96-well thermocycler. HPLC purification of azide-labeled variable region oligo 1 was performed on an Agilent 1260 Infinity II using a PRP-1 reversed-phase HPLC column from Hamilton (79425). HPLC was performed with ACN as an organic solvent and 50 mM TEAA as an ion-pairing reagent. Our HPLC protocol involved 2 min at 95% 50 mM TEAA and 5% ACN followed by a ramp at constant gradient over 28 min to final proportions of 50% 50 mM TEAA and 50% ACN. Plasma cleaning was conducted with a PDC-001-HP plasma cleaner from Harrick Plasma. All imaging was carried out on a Nikon Eclipse Ti2 microscope with brightfield imaging with a 10x objective and 1.5x intermediate magnification switching knob for 15x total magnification using a Photometrics Prime 95B sCMOS camera. Pixel size was 730 nm for this configuration and the field of view (FOV) was 876 x 876 μm^2^. Chamber flow was controlled with a semi-automated Harvard Apparatus PHD Ultra syringe pump (703007).

### State space modeling

We employed the state space model shown in **Figure 2a and b** and **SI Figure 1.** Equilibrium behavior was plotted as the value of a state’s Boltzmann weight over the partition function (sum of all state Boltzmann weights). Linear dynamical systems kinetic modeling was carried with a matrix exponential simulation where the state transition matrix was taken as the matrix representation of **Figure 2a and b**. Stochastic single-molecule modeling utilized a modified Gillespie algorithm (34) with uniform time step. Kinetic fits for **Figure 3c** were performed by fitting kinetic responses of the closed state fraction with maximum likelihood, modeling the number of bound receptors at each timepoint as a binomial random variable with the success probability given by the kinetic model 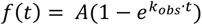. The reported parameter *k_fit_* was calculated as *A* · *k_obs_* from the fit parameters as a proxy for initial kinetic rate capable of handling traces with different degrees of curvature based on equilibration time.

### PDGF-BB nanoswitch assembly

Pooled backbone oligos from IDT were resuspended to 100 µM total oligo concentration in DI water. All variable region oligos were resuspended to 100 µM in DI water. Nanoswitches were assembled from M13mp18 plasmid as reported in previous work (28), with variable region oligos 4 and 5 sequences as specified in **SI Table 2**. Purification of nanoswitches post-annealing was carried out with Cytiva Microspin S-400 HR columns using the manufacturer’s protocol. Purified nanoswitches were quantified by running (under assumptions of 100% yield from purification) 3.85 ng of purified nanoswitch on a 0.7% agarose gel (28) at 100 V for 100 min and comparing the intensity with the reference 3 kb band of the 1 kb Plus DNA ladder, which had been diluted such that 1.04 ng of DNA was present in the 3 kb band. Intensities of the nanoswitch and reference bands were compared to determine the amount of DNA in the nanoswitch band and infer the concentration of the purified nanoswitch sample. Purified nanoswitches were stored at 4 °C for up to 6 months.

### Variable region 1 oligo labeling and purification

We first mixed 25 µL of the 5’ amine-labeled Var1 oligonucleotide (**SI Table 2**) at 100 µM with 3 µL 7.5% w/v sodium bicarbonate and 2.5 µL of NHS-Azide at 100 mM in DMSO and incubated at room temperature overnight. We then carried out an ethanol precipitation on the mixture and resuspended in 25 µL of DI water. We then HPLC purified the sample with the protocol specified above for purification.

### Sensor surface functionalization

Glass slides were sonicated in 2-propanol for 10 min, washed in DI water, dried with N_2_, and placed in an oven at 67 °C for at least 10 min. Slides were then plasma-cleaned for 10 min with 20 mmHg oxygen at 500 mTorr pressure. Following plasma cleaning, slides were transferred briefly to a staining jar containing 42 mL acetone. Next, slides were transferred to a staining jar with a mixture of 40 mL acetone and 1.2 mL Vectabond reagent for 5 min, after which they were briefly transferred to another staining jar with 42 mL acetone before being washed with DI water and dried with N_2_. Slides were then placed in a 120 °C oven for 30 min to cure. After curing, the slides were removed from the oven to cool. Functionalization solution was prepared by adding 1.5 µL of 200 µM DBCO-PEG4-NHS in DMSO and 1.5 µL of 5 µM variable region oligo 1 (labeled with a 5’ azide group) to 297 µL of 10% w/v 5 kDa MPEG-SVA in 0.1 M potassium borate buffer at pH 8.1. Once the slides had cooled to room temperature, a custom silicone gasket in the shape of the flow chamber was placed on the slides and filled with 45 µL of functionalization solution and incubated for 1.5 h. The gasket was then washed with DI water, dried with N_2_, and filled again with 45 µL of freshly prepared functionalization solution for another 1.5 h. The slides were washed again with DI water and dried with N_2_. The silicone gasket was then removed, and a custom fluidic chamber of the same shape was placed to cover the functionalized region of the glass slide. Chambers were sealed and stored in a Parafilm-sealed slide mailer at 4 °C for up to two weeks before use.

### Sensor assembly

On the day of use, the functionalized slides were unsealed and the inlet and outlet were fitted with press-fit tubing connectors. Slides were then secured on the Nikon Ti2 microscope stage for imaging. Fluidic tubing for the outlet was fitted with a metal tube on one end to connect to the chamber outlet tubing connector and a luer on the other to attach to a 5 mL syringe connected to a syringe pump. Inlet tubing was fitted on one end with a metal tube to connect to the chamber inlet connector. The inlet tubing was kept as short as possible (~15 cm) to minimize the fluidic path between the sample-containing microcentrifuge tube and the chamber. A small tube rack was affixed to the microscope stage to hold microcentrifuge tubes. 200 µL of 10 mg/mL Roche nucleic acid blocking reagent in 1x PBS was pumped through the chamber at 50 µL/min and then incubated for 30 min, after which an additional 200 µL of solution was pumped through at the same flow rate and then incubated for another 30 min. The chamber was then flushed with 250 µL of MASCS buffer and injected with 100 µL of 100 pM PDGF-BB nanoswitch at 50 uL/min and then incubated for 20 min. During this period, 10 µL of 10 mg/mL C1 streptavidin Dynabeads were washed three times in MASCS buffer using a magnetic tube rack, and then resuspended in 100 µL of 250 nM 2 kDa MPEG biotin in MASCS buffer, vortexed, and incubated on a rotor for 15 min. An additional 400 µL of MASCS buffer was then added to bring the total volume of the bead solution to 500 µL. Following nanoswitch incubation, the chamber was flushed with 250 µL of MASCS buffer to remove free nanoswitches. 150 µL of the prepared solution of C1 streptavidin Dynabeads was then injected at a flow rate of 40 µL/min to attach the beads to the distal end of the surface-bound nanoswitches. Immediately following bead injection, 200 µL of 100 µM 2 kDa MPEG biotin in MASCS buffer was injected at 50 µL/min and then incubated for an additional minute to fully passivate the beads. The chamber was then flushed by flowing 200 µL of MASCS buffer at 100 µL/min, followed by 200 µL of buffer at 500 µL/min to remove non-specifically bound beads and bead aggregates. Finally, 200 µL of buffer was pumped through the chamber at 50 µL/min.

### MASCS experiments

All MASCS experiments were performed in 1x TBS, pH 7.6 with 0.05% v/v Tween20. Following sensor assembly, bead position was recorded under 50 µL/min flow in MASCS buffer to set a baseline reference position. All recordings were 50-frame videos recorded at 20 Hz using Nikon NIS-Elements software for semi-automated acquisition. In all recordings, flow at 50 µL/min was programmed for 10 s before the start of video acquisition and 8 s after the start of video acquisition for a total of 18 s. In addition to periods of video acquisition, pump-driven fluidic flow only occurred during sample injections and force-induced partial resets. After the initial baseline video, a second recording of bead positions was carried out 10 min later. To inject new samples of varying target concentrations, the inlet tubing was transferred to a microcentrifuge tube containing the new sample volume and 100 µL of sample was injected at 300 µL/min. Following injection, bead position recordings were taken at 3-min intervals for the duration of the sensing window unless otherwise specified. All recordings of bead position were taken in MASCS buffer.

For the association experiments in **Figure 4e**, the baseline video and 10 min post-baseline video were taken as specified above. Buffer was then injected, and bead position under flow was recorded over a 30-min sensing window to confirm sensor stability. Next, PDGF-BB in MASCS buffer was injected at concentrations of 0 fM, 100 fM, 320 fM, 1 pM, or 3.2 pM, and bead position was recorded over a 120-min sensing window. For the dissociation experiments in **Figure 4f**, the baseline video and 10 min post-baseline video were taken as specified above. Buffer was then injected, and bead position under flow was recorded over a 30-min sensing window to confirm sensor stability. Next, we injected 320 fM PDGF-BB in buffer and recorded the bead position under flow over a 120-min sensing window. Buffer was then injected and the bead position was recorded over a 120-min sensing window. For the force-induced partial reset experiment in **Figure 4g**, the baseline video and 10 min post-baseline video were taken as specified above. Buffer was then injected, and bead position under flow was recorded over a 30-min sensing window to confirm sensor stability. We then injected 3.2 pM PDGF-BB in buffer and recorded bead position under flow over a 60-min sensing window. Force-induced partial reset was achieved with a 50 µL/min constant flow, recording bead position every 30 s. Following reset, bead position under flow was recorded over a 21-min sensing window with the standard 3-min interval. For the intermittent detection of PDGF-BB in buffer (**Figure 5a-d**), we again recorded the baseline video and 10 min post-baseline video. We then performed a series of injections of PDGF-BB at 0, 50, 100, 200, or 500 fM with 30-min sensing windows after each injection. After the 500 fM sensing window, force-induced partial reset was achieved with 1 min of 500 µL/min flow followed by 30 min of 50 µL/min flow with the standard 3-min sampling interval. We then repeated the previously described series of injections and sensing windows. During the second 500-fM sensing window, the syringe on the syringe pump was replaced and an additional recording of bead position was taken 40 min after the start of the sensing window. Finally, we performed a second identical period of force-induced partial reset, followed by a third repeat of the series of injections and sensing windows.

### MASCS data analysis

First, we identified individual bead-linked nanoswitches. The first frame of the initial video of bead positions under flow was processed to identify individual bead-linked nanoswitches by thresholding to binarize the image using OpenCV. The objects identified by this process were filtered based on: (1) object size corresponding to size of single beads (depends on illumination, number of particles, and binarization, empirically determined for each sensor), (2) object center > 8.7 µm from the edge of the field of view, and (3) object center is > 5.5 µm from the center of other identified objects. Objects that meet all three requirements were identified as trackable individual bead-linked nanoswitches. Next, for each video of bead position under flow, the position of all trackable particles was calculated in each frame using a two-dimensional gaussian fit of a cropped 6.5 x 6.5 µm^2^ image about the particle centroid as determined from the previous binarized image. The average position and standard deviation of the position in x- and y-axes were then calculated for each particle in each video of bead position under flow. Non-specifically bound (NSB) particles were those with sufficiently low standard deviations in position in the axis transverse to the direction of flow (x-axis) across all videos (*σ_x_* threshold between 44–60 nm, empirically determined for each sensor). NSB particles were used as fiducial markers to correct for the effect of sample drift on the mean positions of beads in each video, using a rigid body transformation without rotation to align NSB particles in a given video to the initial baseline video. For each video taken after the initial video, the shift in drift-corrected average position for all particles was computed.

After tracking, the particle state was digitized for each video based on three criteria: (1) particle standard deviation in position in the axis aligned with direction of flow (y-axis) indicating specifically bound nanoswitch attachment (7.3 nm < *σ_y_* < 365 nm), (2) standard deviation in position in the axis transverse to the direction of flow (x-axis) indicating specifically bound nanoswitch attachment (60 nm < *σ_x_* < 146 nm), and (3) shift in drift-corrected position in the axis aligned with direction of flow. Particles that met the first two criteria and exhibited a sufficiently small shift from baseline position in the third criterion were identified as unbound particles. A sufficiently small shift in baseline position was taken as a shift from baseline position within *y_baseline_* ± 3 · *σ_y_shift_unbound_*, where *σ_y_shift_unbound_* was the standard deviation of a one-dimensional gaussian fit of the distribution of the mean position shifts for all tracked particles between the baseline video and the second video of the first 30min blank sensing window (~20 min later) prior to target injection. Particles that met the first two criteria and exhibited a shift from the mean baseline position in the third criterion within the range *y_baseline_* + *y_shift_* ±3 · *σ_y_shift_unbound_* were identified as bound particles. Here, *y_shift_* corresponds to the size of the loop formed by the nanoswitch in the closed state and was determined by fitting a double gaussian to the distribution of the mean position shifts for all tracked particles between the baseline video and a manually-selected video after target injection—this was typically ~170 nm. Particles that failed to meet the first two criteria or did not exhibit a shift from baseline position in the third criterion consistent with unbound/bound identification were characterized as unidentified particles.

Following digitization, we computed fraction bound statistics and performed subsetting. Fraction bound statistics were computed as the number of particles identified as bound divided by the sum of particles identified as either bound or unbound. Subsetting for a given sensing window was performed by identifying particles that were in the unbound conformation for the final two videos of the previous sensing window and the first video of the current sensing window. We applied a correction factor of 0.25 to the fraction bound statistics—applied both with and without subsetting—to account for the fraction of nanoswitches that were taken to be incapable of binding, likely due to improper assembly. This correction factor was empirically estimated from observation of subsetted MASCS association experiments. The correction factor was chosen such that subsetting would produce matching kinetic responses for a fixed target concentration independent of ensemble fraction bound for all target concentrations tested in **Figure 4e,h**. Kinetic fits for **Figure 4e** were performed by fitting kinetic responses of the closed state fraction with maximum likelihood, where we model the number of bound receptors at each timepoint as a binomial random variable with the success probability given by the kinetic model 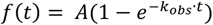.

## Acknowledgments

The authors would like to acknowledge Michael Eisenstein for his assistance in editing drafts of the manuscript.

## Funding

The Helmsley Trust (H.T.S)

Welcome LEAP SAVE program (H.T.S)

Stanford Center for Digital Health (H.T.S)

## Author contributions

Conceptualization: B.W., H.T.S.

Methodology: B.W., J.J., S.Y., M.B., B.Z.

Investigation: B.W. J.J.

Supervision: M.B., B.Z., A.D., H.T.S.

Writing—original draft: B.W.

Writing—review & editing: B.W., H.T.S.

## Data, code, and materials availability

Data and code for this work will be uploaded to Zenodo or the platform of preference for the editor.

## Supplementary Materials

Please see the Supplementary Materials document for this manuscript.

