## Supplemental Information for "Sub-picomolar intermittent molecular monitoring with a mechanically actuated single-molecule continuous sensor"


Benjamin Wollant *et al.*

*Corresponding author. Email: tsoh@stanford.edu


**This PDF file includes:**

Supplementary Discussion
Figs. S1 to S14
Table S1

### Supplementary Text

#### <u>Supplementary Note 1</u>: Equilibrium behavior of the nanoswitch state space model

To study the equilibrium behavior of our state space model, we used the affinities of the paratopes ($K_{d_1}$, $K_{d_2}$, and $C_{eff}$) to calculate the Boltzmann weights assigned to each state in order to create an equilibrium model of state occupancy for different target concentrations (**Figure S1**). Using this model, the fraction of nanoswitch receptors in the closed conformation state C can be expressed as

$$\frac{[T] \cdot C_{eff}}{K_{d_1} \cdot K_{d_2} + K_{d_1} \cdot [T] + K_{d_2} \cdot [T] + [T]^2 + [T] \cdot C_{eff}} \quad (1)$$

where $[T]$ is target concentration. **Figure 2c** plots the state occupancy for all macrostates as a function of target concentration for $K_{d_1} = K_{d_2} = 1$ nM and $C_{eff} = 50$ nM in the unforced mode and illustrates two key features of the nanoswitch equilibrium response. First, the nanoswitch responds, in terms of closed fraction, to far lower target concentrations than either paratope individually. In the parameterization specified above, the bivalent nanoswitch receptor exhibits an $EC_{50}$ more than 1.5 orders of magnitude lower than the $K_d$ of the paratopes. Second, in contrast to the typical sigmoid response of monovalent receptors, the nanoswitch exhibits a hook effect with a peak of state C fractional occupancy at a given target concentration, beyond which the state C fraction decreases and the state D fraction increases (**Figure 2c)**. Using the Boltzmann weights of our simplified model, it can be shown that the fraction of state C peaks at

$$T_{peak} = \sqrt{K_{d_1} \cdot K_{d_2}} \quad (2)$$

with a maximum value of

$$\frac{C_{eff}}{K_{d_1} + K_{d_2} + C_{eff} + 2\sqrt{K_{d_1} \cdot K_{d_2}}} . \ (3)$$

Thus varying $K_{d_1}$, $K_{d_2}$ and $C_{eff}$ can modulate the equilibrium response of the nanoswitch to best fit the needs of a given sensing task, as shown in **Figure S2**. Specifically, increasing $C_{eff}$ scales and shifts the closed state fraction upwards (**Figure S2a**). Functionally, increasing $C_{eff}$ moves the relevant rising part of the response curve to lower target concentrations to enable more sensitive detection and increases the maximum fraction of closed state receptors. Decreasing paratope $K_d$ (higher affinity) scales the response curve up and shifts it to lower target concentrations (**Figure S2b**). Functionally, decreasing $K_d$ moves the relevant part of the response curve to lower target concentrations for increased sensitivity.

To extend our equilibrium model to the ***F*** mode, we note that the mechanical tensioning of the construct prevents the closed state from being accessed (**Figure 2d)**. In contrast, transitions between the open conformation states are unchanged under mechanical force. Thus, we can use the same model but with the parameterization that $C_{eff} = 0$ nM, which ensures that the equilibrium fraction of the closed state is 0. **Figure 2d** plots state occupancy as a function of target concentration for $K_{d_1} = K_{d_2} = 1$ nM and $C_{eff} = 0$ nM in the forced mode. As expected, there is no fraction of nanoswitch receptors in the closed state. However, the inability to access the closed state results in higher fractions of receptors in singly and doubly bound states at target concentrations near the paratope $K_d$ values relative to the unforced mode. This suggests that although the closed state can be eliminated at equilibrium in the forced mode, other states bound to target molecules with open conformations will continue to exist if the target concentration is sufficiently high.

#### Supplementary Note 2: LDS modeling overview

For our LDS modeling, we defined the time-dependent state vector $\boldsymbol{x_t} = [x_a(t),\ x_{b1}(t),\ x_{b2}(t),\ x_c(t),\ x_d(t)]$ where each component corresponds to the states defined in **Figure 2** and the transitions between these states are specified for unforced and forced modes in terms of paratope rate constants ($k_{on_1}, k_{off_1}, k_{on_2}, k_{off_2}$), effective concentration ($C_{eff}$), and target concentration ([T]). These state transitions can be compiled into a state transition matrix (**Figure S3**). State transition matrices were used in a standard LDS model with $\dot{\boldsymbol{x}} = A\boldsymbol{x}$ where $\boldsymbol{x}$ is the state vector, $A$ is the state transition matrix, and $\dot{\boldsymbol{x}}$ is the instantaneous rate of change of the state vector. A standard matrix exponential approach was used to simulate the state fractions over time with the given LDS model.

#### Supplementary Note 3: Quasi-two-state kinetics of MASCS

Nanoswitch kinetic behavior can be shown to function like a quasi-two-state system under certain conditions. We begin our analysis of nanoswitch kinetic behavior by examining the case where all nanoswitches begin in the fully unbound state A—*i.e.*, the initial state vector is $\boldsymbol{x_0} = [1,\ 0,\ 0,\ 0,\ 0]$, and the receptor is in the unforced mode (**Figure 2a**). For all simulations evaluated here, we utilized parameter values of $k_{on_1} = k_{on_2} = 1 \cdot 10^6\ (M \cdot s)^{-1}$, $k_{off_1} = k_{off_2} = 1 \cdot 10^{-3}\ s^{-1}$ and $C_{eff} = 50 \cdot 10^{-9}\ M$. **Figure 2e** shows the nanoswitch response of the state fraction over time for $[T] = 100\ pM$. We observed limited state fractions for $x_{b1}(t)$ and $x_{b2}(t)$ during equilibration and equilibrium, and even smaller state fractions for $x_d(t)$, which is expected for $[T] \ll C_{eff}$. The trace of $x_c(t)$ closely matches first-order kinetics describing a typical two-state system exhibiting monoexponential behavior. When we modeled $x_c(t)$ for a range of different target concentrations where $[T] \ll C_{eff}$, we observed similar monoexponetial behavior (**Figure 2f)**, further suggesting that the nanoswitch behaves like a quasi-two-state system with first-order kinetics under certain conditions. Indeed, given $\boldsymbol{x_0} = [1,\ 0,\ 0,\ 0,\ 0]$ and $[T] \ll C_{eff}$, $x_c(t)$ can be well described by fitting with first-order kinetics (**Figure S4**).

To understand how the model parameters influence quasi-two-state kinetics, we derived an analytical heuristic for the equilibration rate constant of the two-state approximation, $k_{eq}$, as

$$\tilde{k}_{eq} = \tilde{k}_{on}\,[T] + \tilde{k}_{off} \tag{4}$$

where

$$\tilde{k}_{on} = 2 \cdot k_{on} \cdot \left( \frac{k_{on} \cdot C_{eff}}{k_{on} \cdot (C_{eff} + [T]) + k_{off}} \right) \tag{5}$$

and

$$\tilde{k}_{off} = 2 \cdot k_{off} \left( \frac{k_{off}}{k_{on} \cdot (C_{eff} + [T]) + k_{off}} \right) \tag{6}$$

given $[T] \leq K_{d_1}, K_{d_2}$, $\boldsymbol{x_0} = [1,\ 0,\ 0,\ 0,\ 0]$, and with the simplifying assumptions $k_{on} = k_{on_1} = k_{on_2}$ and $k_{off} = k_{off_1} = k_{off_2}$. The above heuristic fits the LDS model very well (**Figure S4**) and can be understood intuitively from the state space diagram in **Figure 2a**. Specifically, nanoswitches in the fully unbound state bind free target at a rate of $2 \cdot k_{on}[T]$, and nanoswitches in the closed state dissociate at a rate of $2 \cdot k_{off}$ where the factor of two stems from the two pathways to singly bound states in both cases. The scaling factor (in parentheses) in Supplementary Equation 5 corresponds to the fraction of nanoswitches in singly bound states (following association from the fully unbound state) that end up transitioning to the closed state; the numerator is the rate of transition to the closed state, and the denominator is the sum of all transition rates from singly bound states. Similarly, the scaling factor in Supplementary Equation 6 corresponds to the fraction of nanoswitches in singly bound states (following dissociation from the closed state) that end up transitioning to the fully unbound state. Although the denominator of both scaling factors depends on $k_{on} \cdot [T]$, corresponding to the transition to the doubly bound state, this dependence can be neglected provided $C_{eff} \gg T$.

For most parameterizations, it can be shown that $\tilde{k}_{on} \approx 2 \cdot k_{on}$ and $\tilde{k}_{off} \ll k_{off}$. Thus, we expect the nanoswitch to have an effective on-rate comparable to that the individual paraptopes and an effective off-rate much slower than that of the paratopes, which gives the nanoswitch very high effective affinity. For the parametrization above, and assuming $[T] \ll C_{eff}$, we can compute $\tilde{k}_{on} = 1.96 \cdot 10^6 \ (M \cdot s)^{-1}$ and $\tilde{k}_{off} = 3.92 \cdot 10^{-5} \ s^{-1}$. Thus, for a population of fully unbound nanoswitches such that $\boldsymbol{x_0} \approx [1, 0, 0, 0, 0]$, initial rate measurements of $x_c(t)$ are well modeled with first-order kinetics which enables simple, rate-based methods for pre-equilibrium quantification.

#### Supplementary Note 4: Biphasic response for singly bound states

Nanoswitch kinetic behavior in the unforced mode is not well-modelled by first-order kinetics when the initial population of nanoswitches is not uniformly in the fully unbound state—that is, the state vector (**SI Note 2**) $\boldsymbol{x_0} \neq [1, 0, 0, 0, 0]$. **Figure S5** shows the time evolution in unforced mode for $\boldsymbol{x_0} = [0.83, 0.08, 0.08, 0, 0.01]$. Here, $\boldsymbol{x_0}$ is chosen as the equilibrium state vector for forced mode with the parameterization $k_{on_1} = k_{on_2} = 1 \cdot 10^6 \ (M \cdot s)^{-1}$, $k_{off_1} = k_{off_2} = 1 \cdot 10^{-3} \ s^{-1}$, $C_{eff} = 50 \cdot 10^{-9} \ M$, and $[T] = 100 \ pM$. For the given $\boldsymbol{x_0}$**,** the time of evolution of $x_c(t)$ no longer fits well with a single exponential characteristic of first-order kinetics but is instead biphasic. A short initial phase quickly decays before the system is dominated by a single exponential with a rate constant that matches that of **Figure 2e**. The faster initial phase is generated by the rapid transition of nanoswitches from singly bound states to the closed state. The amount of signal change in each phase is governed by the relative values of $x_{b1}(0) + x_{b2}(0)$ and $x_c(t)$ at equilibrium. The closer $x_{b1}(0) + x_{b2}(0)$ is to $x_c(t)$ at equilibrium for a given target concentration, the more signal change in the first phase and less in the conserved second phase.

#### <u>Supplementary Note 5</u>: Role of force magnitude in force-induced partial reset

The better understand dissociation behavior of MASCS, we compared the simulated dissociation behavior of MASCS with a LDS model under three conditions: (1) unforced, (2) forced with $\alpha = 1$, and (3) forced with $\alpha = 10$ in **Figure S6**. For our analysis, $\boldsymbol{x_0} = [0.17, 0.04, 0.04, 0.74, 0.01]$, $[T] = 0 \; pM$, and the model is parameterized with $k_{on_1} = k_{on_2} = 1 \cdot 10^6 \; (M \cdot s)^{-1}$, $k_{off_1} = k_{off_2} = 1 \cdot 10^{-3} \; s^{-1}$, and $C_{eff} = 50 \cdot 10^{-9} \; M$. Here, $\boldsymbol{x_0}$ is chosen as the equilibrium state in the unforced mode for the given parameterization and $[T] = 100 \; pM$. **Figure S6a,b** plot the fully unbound and closed state fractions, respectively, over time for each condition. In line with **Figure 2g**, the decrease in closed states and increase in fully unbound states is exceedingly slow in the unforced case, taking place over the course of hours. The forced mode greatly accelerates this transition to take place on the order of tens of minutes, on the timescale of the dissociation rate constants of the individual paratopes. While the forced $\alpha = 10$ case leads to a significantly faster decrease in the closed state fraction compared to the forced $\alpha = 1$ case, the difference in the increase in fully unbound state fraction is modest. In the context of our proposed force-induced partial reset mechanism, this result implies that the resetting effect of the forced mode is only secondarily dependent on the magnitude of force used to reset and the resultant accelerated dissociation from the closed state. What is far more important in resetting, and what fundamentally distinguishes the forced mode from the unforced mode**,** is the prevention of transition from singly bound states to the closed state by the tensioning of nanoswitches under mechanical force. Thus, even small, single-digit pN forces capable of tensioning nanoswitch constructs without significantly accelerating paratope-target dissociation can still achieve partial reset and transition nanoswitches from state C. We also note briefly that singly bound states will not necessarily decay to 0 in the forced mode if $[T] \neq 0 \; pM$ (**Figure S7)**, which suggests full resetting of all nanoswitch receptors can only occur in the absence of target.

### <u>Supplementary Note 6</u>: Subsetting based on receptor conformation across multiple timepoints

In practice, subsetting must be carried out based on conformation rather than state, as open conformation states—including fully unbound, singly bound, and doubly bound states—are experimentally indistinguishable. This can confound idealized subsetting behavior, but can be rectified by subsetting based on conformation across multiple sampled timepoints. **Supplementary Figure 8** plots the results of different subsetting conditions on the data from the same single-molecule stochastic simulation with 2,000 nanoswitches simulated with the parameterization $k_{on_1} = k_{on_2} = 1 \cdot 10^6 \ (M \cdot s)^{-1}$, $k_{off_1} = k_{off_2} = 1 \cdot 10^{-3} \ s^{-1}$, and $C_{eff} = 50 \cdot 10^{-9} \ M$ for a 90-minute incubation with 200 pM target. **Figure S8a** plots nanoswitch state fractions over time for all simulated nanoswitches. **Figure S8b** plots nanoswitch state fractions with subsetting every 30 minutes on a single timepoint based on nanoswitches in the fully unbound state. Even though subsetting is carried out at a single time point, the idealized case of subsetting with fully known state information allows for consistent kinetic responses. **Figure S8c** plots nanoswitch state fractions with subsetting every 30 minutes on a single timepoint based on nanoswitches with open conformations. In practice, these states are indistinguishable experimentally with the conformation-based readout mechanism of MASCS. When subsetting is carried out based on the open conformation shared by multiple states, this leads to inconsistent kinetic behavior when subsetted on a single timepoint. The kinetic response of the closed state fraction becomes biphasic over time as the subsets begin to include increasing numbers of nanoswitches in singly bound and doubly bound states. Most notably, the singly bound states have short lifetimes and contribute to the behavior described in **SI Note 4**. **Figure S8d** plots nanoswitch state fractions with subsetting every 30 minutes on multiple time points (0, 2.5, and 5 minutes after the start of the subset) and on nanoswitches in the fully unbound state in at each timepoint. As expected, a consistent kinetic response is produced in this case. **Figure S8e** plots nanoswitch state fractions with subsetting every 30 minutes on multiple time points (0, 2.5, and 5 minutes after the start of the subset) and on nanoswitches with open conformations at each timepoint. Here, when subsetting utilizes multiple timepoints, a more consistent kinetic response is produced compared to **Figure S8c** despite relying on imperfect conformation information. Practically, this suggests that single-molecule subsetting can produce consistent kinetic responses for identical target concentrations using nanoswitch conformation information if multiple timepoints (videos) are incorporated in subset determination. Multiple videos at different timepoints allows for exclusion of nanoswitches that are in short-lived singly bound states, which typically transition quickly to the closed and lead to confounding biphasic behavior.

#### Supplementary Note 7: Evaluating MASCS performance based on paratope kinetic rate constants

Nanoswitch kinetic behavior is largely determined by paratope kinetic parameters. As such, it is important to understand how paratope $k_{on}$ and $k_{off}$ impact nanoswitch performance. Per the quasi-two state kinetics discussed in **SI Note 3**, the effective on-rate of the nanoswitch largely determined by the sum of paratope $k_{on}$ values. As such, it is preferable to have high paratope $k_{on}$ values for faster signal accumulation such that signal can be differentiated from background and quantified on reasonable timescales for low-abundance sensing. In regimes where the equilibration time is long compared to the duration of the sensing window, the accumulated fraction of receptors during the window will be small and very nearly linear with time. Under these conditions and provided $k_{on} \cdot C_{eff} >> k_{on} \cdot [T]$ and $k_{on} \cdot C_{eff} >> k_{off}$ (which implies the effective off-rate is exceedingly slow), then $f_{bound}(t) \approx 2 \cdot k_{on} \cdot [T] \cdot t$ , where $k_{on}$ is the association rate of the individual paratopes (which are assumed to be identical for simplicity; **SI Equations 5, 6**). Given a sensing window of duration $t_{window}$, then the fraction bound at the end of the sensing window will be $f_{bound}(t_{window}) \approx 2 \cdot k_{on} \cdot [T] \cdot t_{window}$. As a simplified evaluative framework, consider quantification with MASCS based on the linear fitting of subsetted association behavior where there will be some minimum fraction bound at the end of the sensing window $f_{min}$ such that the fitted slope of the association behavior is greater than the slope for the LOQ of the sensor. Here LOQ is defined at the target concentration that produces a fitted slope (signal) of $\mu_{blank} + 10 \cdot \sigma_{blank}$ where $\mu_{blank}$ is the mean value of the fit slopes for blank measurements and $\sigma_{blank}$

is the standard deviation of these measurements. Then $LOQ = \frac{f_{min}}{2 \cdot k_{on} \cdot t_{window}}$. Thus, lower LOQs for MASCS can be achieved through (1) faster paratope association rates, (2) longer sensing window durations or (3) lower noise in MASCS (lower false positive receptor state identification) to reduce the $f_{min}$ and minimum fitted slope required to quantify target concentration. As an example, for a $t_{window} = 30$ minutes, $k_{on} = 5 * 10^5 \ M^{-1} \ s^{-1}$ and $f_{min} = 0.01$, then $LOQ = \frac{0.01}{[(2*5*10^5 \ M^{-1} \ s^{-1},)*1800 \ s]} = 5.55 \ pM$. A more comprehensive characterization of how sensing window $t_{window}$ and $k_{on}$ determine the accumulated fraction bound and thus the LOQ of MASCS can be found in **Figure S14**.

With regards to $k_{off}$, the key design consideration for MASCS concerns force-induced partial reset. $k_{off}$ of individual paratopes sets the upper limit on the speed of force-induced partial reset as the transition from singly bound to fully unbound states is set by $k_{off}$ and cannot be accelerated beyond this limit under force. Thus $k_{off}$ must be sufficiently fast that enough nanoswitches can be reset to fully unbound states during partial reset. The specific value for $k_{off}$ depends on the sensing application and the amount of time that can be devoted to a window of force-induced partial reset during which sensing is not performed. As an example, $k_{off}$ values between $1 * 10^{-2} \ s^{-1}$ and $1 * 10^{-3} \ s^{-1}$ allow for lifetimes between $\tau = 100 \ s$ and $\tau = 1,000 \ s,$ which should be suitable for many settings with low-abundance intermittent molecular monitoring where readout intervals of tens of minutes to an hour are desirable. Much slower $k_{off}$ values will greatly reduce the efficacy of force-induced partial reset. Additionally, faster $k_{off}$ values may result in nanoswitches that have too short of lifetimes under force for high accuracy readout of MASCS based on tensioning nanoswitch constructs.

### Supplementary Figures

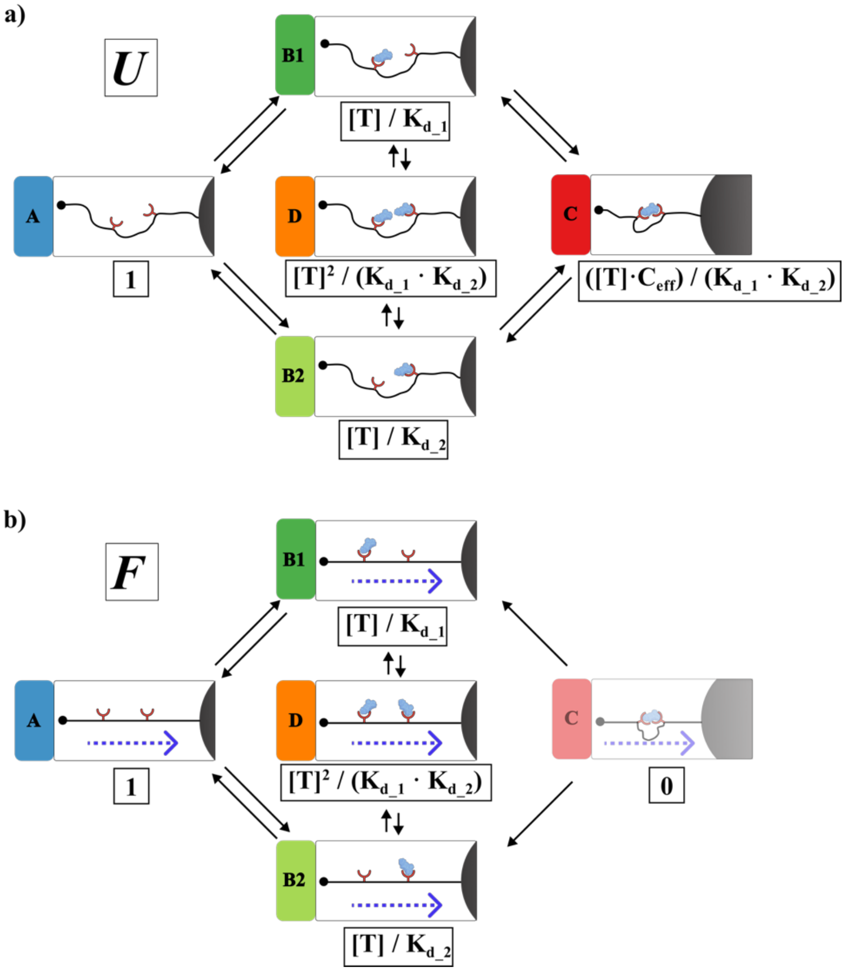



**Supplementary Figure 1:** State diagrams for nanoswitch receptor with Boltzmann state weights overlaid (boxes) for **a**) unforced and **b**) forced modes. State occupancy at equilibrium is equal to the Boltzmann weight over the partition function (sum of all Boltzmann state weights).

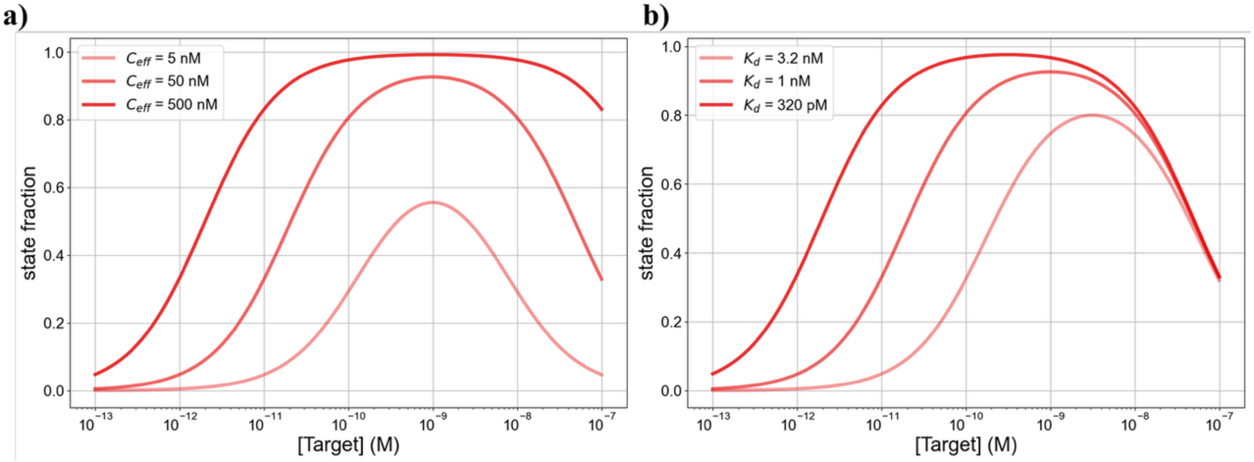


**Supplementary Figure 2:** Tuning of nanoswitch closed state fraction at equilibrium. **a)** Nanoswitch equilibrium behavior with varying $C_{eff}$. Nanoswitch model is parametrized with $K_{d_1} = K_{d_2} = 1\ nM$. **b)** Nanoswitch equilibrium behavior with varying $K_d$ where $K_d = K_{d_1} = K_{d_2}$. Nanoswitch model is parametrized with $C_{eff} = 50\ nM$.

$$A_{standard} =$$

$$\begin{bmatrix}
-(k_{on_1} \cdot [T] + k_{on_2} \cdot [T]) & k_{off_1} & k_{off_2} & 0 & 0 \\
k_{on_1} \cdot [T] & -(k_{off_1} + C_{eff} \cdot k_{on_2} + k_{on_2} \cdot [T]) & 0 & k_{off_2} & k_{off_2} \\
k_{on_2} \cdot [T] & 0 & -(k_{off_2} + C_{eff} \cdot k_{on_1} + k_{on_1} \cdot [T]) & k_{off_1} & k_{off_1} \\
0 & C_{eff} \cdot k_{on_2} & C_{eff} \cdot k_{on_1} & -(k_{off_1} + k_{off_2}) & 0 \\
0 & k_{on_2} \cdot [T] & k_{on_1} \cdot [T] & 0 & -(k_{off_1} + k_{off_2})
\end{bmatrix}$$

$$A_{homodimer} =$$

$$\begin{bmatrix}
-(2 \cdot k_{on_1} \cdot [T] + 2 \cdot k_{on_2} \cdot [T]) & k_{off_1} & k_{off_2} & 0 & 0 \\
2 \cdot k_{on_1} \cdot [T] & -(k_{off_1} + C_{eff} \cdot k_{on_2} + 2 \cdot k_{on_2} \cdot [T]) & 0 & k_{off_2} & k_{off_2} \\
2 \cdot k_{on_2} \cdot [T] & 0 & -(k_{off_2} + C_{eff} \cdot k_{on_1} + 2 \cdot k_{on_1} \cdot [T]) & k_{off_1} & k_{off_1} \\
0 & C_{eff} \cdot k_{on_2} & C_{eff} \cdot k_{on_1} & -(k_{off_1} + k_{off_2}) & 0 \\
0 & 2 \cdot k_{on_2} \cdot [T] & 2 \cdot k_{on_1} \cdot [T] & 0 & -(k_{off_1} + k_{off_2})
\end{bmatrix}$$

**Supplementary Figure 3:** State transition matrices for the standard nanoswitch model (top) and the homodimer target nanoswitch model (bottom) used in kinetic modeling of unforced mode.

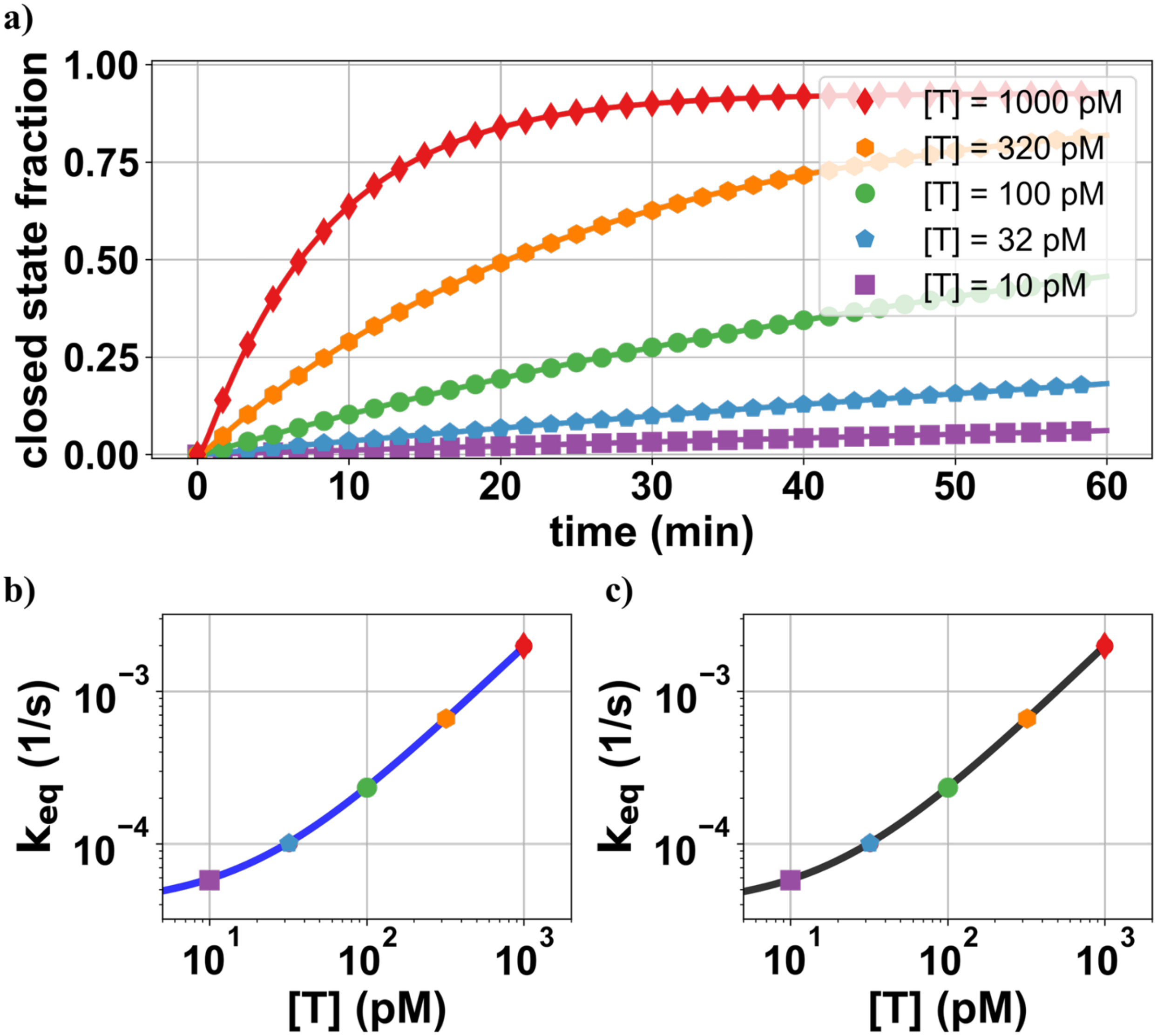


**Supplementary Figure 4:** Fitting of nanoswitch kinetics of closed state formation from the LDS model in the unforced mode. The model was parameterized as $k_{on_1} = k_{on_2} = 1 \cdot 10^6 \, (M \cdot s)^{-1}$, $k_{off_1} = k_{off_2} = 1 \cdot 10^{-3} \, s^{-1}$, and $C_{eff} = 50 \cdot 10^{-9} \, M$ (and implicitly $K_{d_1} = K_{d_2} = 1 \cdot 10^{-9} \, M$). **a)** LDS modeling of the closed state fraction for different target concentrations. **b)** Fit of equilibration rate constants from individual target concentration LDS simulations with a two-state system. Each trace in **a** was fitted for $k_{eq}$ with $f_{closed}(t) = A \cdot e^{-(k_{eq} \cdot t)}$, and the resulting $k_{eq}$ values and associated target concentrations were then fitted with $k_{eq} = k_{on} \cdot [T] + k_{off}$ for a two-state system ($R^2 = 1.00$). **c)** Overlay of analytical heuristic (see **Supplementary Equations 4, 5,** and **6**) with previously fitted $k_{eq}$ values ($R^2 > 0.99$). This analysis confirms that the nanoswitch model functions like a quasi-two state system with first-order kinetics and that the analytical heuristic well approximates this quasi-two-state behavior when $[T] \ll C_{eff}$.

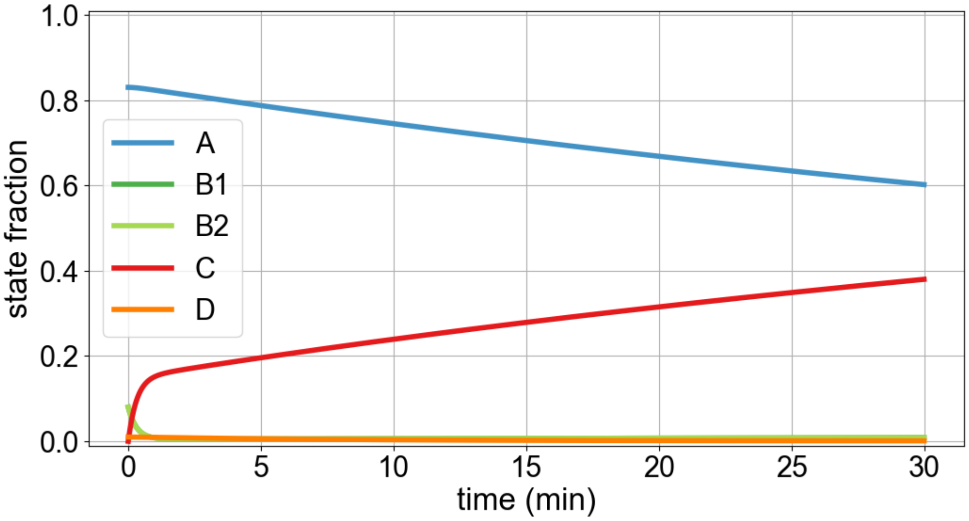


**Supplementary Figure 5:** LDS modeling of MASCS kinetic behavior in the unforced mode for $[T] = 100\ pM$ and initial state fractions of states A, B1, B2, C and D of 0.83, 0.08, 0.08, 0 and 0.01, respectively. The model is parameterized with $k_{on_1} = k_{on_2} = 1 \cdot 10^6\ (M \cdot s)^{-1}$, $k_{off_1} = k_{off_2} = 1 \cdot 10^{-3}\ s^{-1}$, and $C_{eff} = 50 \cdot 10^{-9}\ M$, and with $[T] = 100\ pM$.

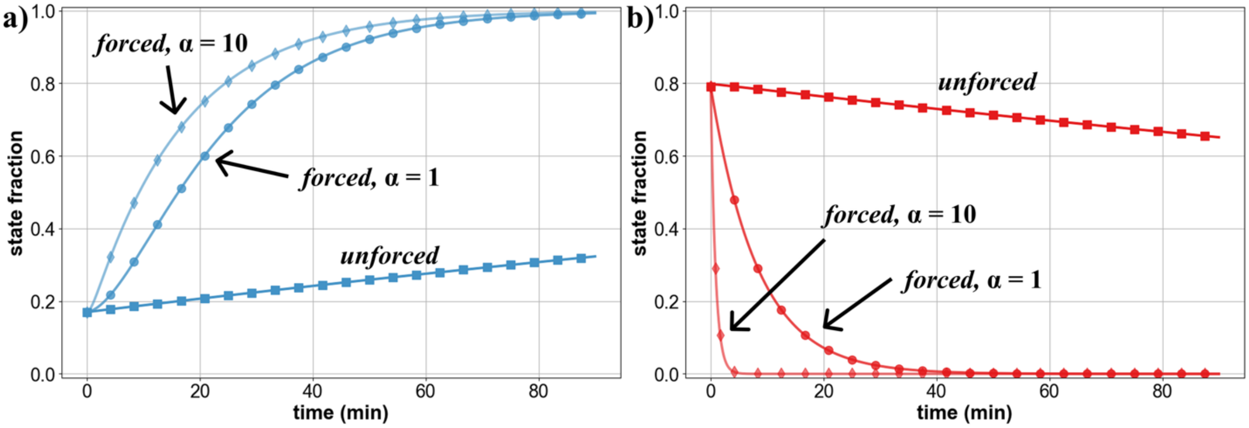


**Supplementary Figure 6:** Comparison of nanoswitch dissociation behavior under three conditions: (1) unforced mode, (2) forced mode with $\alpha = 1$, and (3) forced mode with $\alpha = 10$. Behavior is simulated with LDS modeling of MASCS with $\boldsymbol{x_0} = [0.17, 0.04, 0.04, 0.74, 0.01]$ for all three conditions. The model is parameterized with $k_{on_1} = k_{on_2} = 1 \cdot 10^6 \, (M \cdot s)^{-1}$, $k_{off_1} = k_{off_2} = 1 \cdot 10^{-3} \, s^{-1}$, $C_{eff} = 50 \cdot 10^{-9} \, M$ and $[T] = 0 \, pM$. **a)** Fully unbound state fractions. **b)** Closed state fractions.

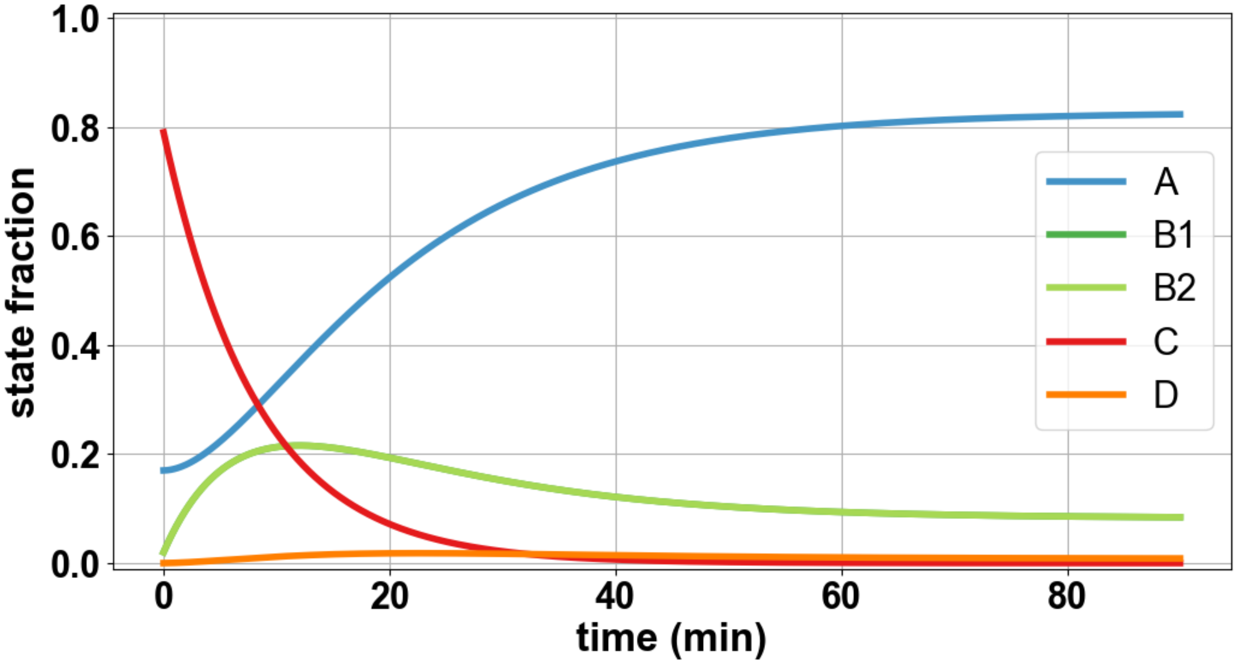


**Supplementary Figure 7:** Dissociation in the forced mode with a nonzero target concentration. Simulation was carried out with an LDS model where $\boldsymbol{x_0} = [0.17, 0.04, 0.04, 0.74, 0.01]$, $[T] = 0\ pM$, and the model was parameterized by $k_{on_1} = k_{on_2} = 1 \cdot 10^6\ (M \cdot s)^{-1}$, $k_{off_1} = k_{off_2} = 1 \cdot 10^{-3}\ s^{-1}$, $C_{eff} = 50 \cdot 10^{-9}\ M$, and $\alpha = 1$.

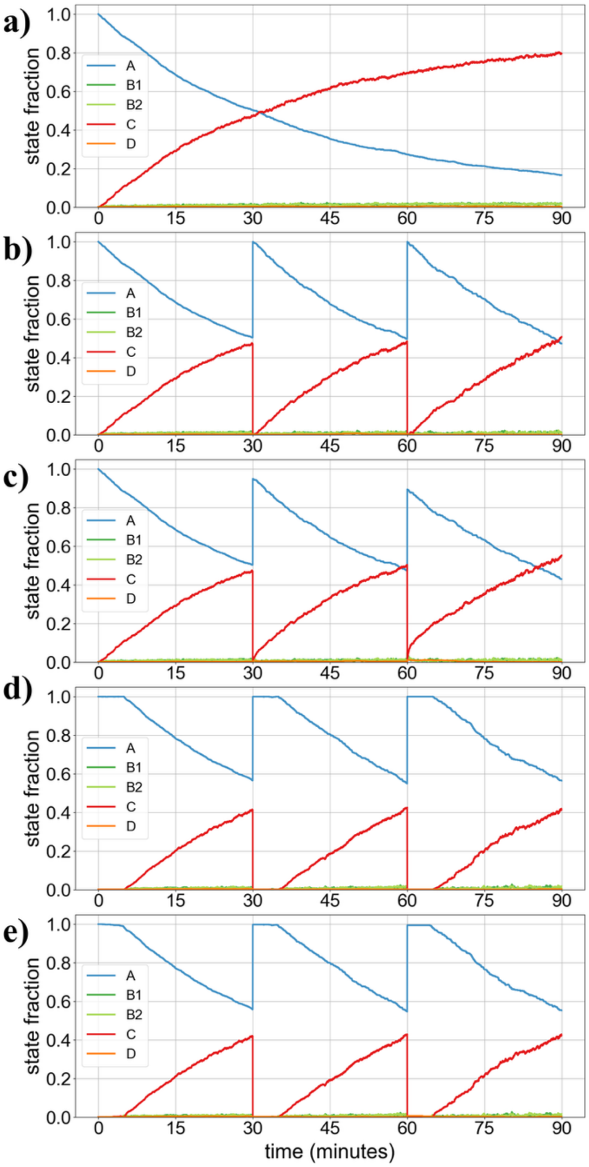


**Supplementary Figure 8:** Evaluating the effect of subsetting across multiple time-points based on conformation. All plots are of the same single-molecule stochastic simulation of 2,000 nanoswitches with the parameterization $k_{on_1} = k_{on_2} = 1 \cdot 10^6 \ (M \cdot s)^{-1}$, $k_{off_1} = k_{off_2} = 1 \cdot 10^{-3} \ s^{-1}$, $C_{eff} = 50 \cdot 10^{-9} \ M$ for a 90-minute incubation with 200 pM of target. **a)** Nanoswitch state fractions over time for all simulated nanoswitches. **b)** Nanoswitch state fractions with subsetting every 30 minutes at a single timepoint based on nanoswitches in the fully unbound state (A). **c)** Nanoswitch state fractions with subsetting every 30 minutes at a single timepoint based on nanoswitches with open conformations (states A, B1, B2, D). **d)** Nanoswitch state fractions with subsetting every 30 minutes at multiple time-points (0, 2.5, and 5 minutes after the start of the subset) and on nanoswitches in the fully unbound state in at each timepoint. **e)** Nanoswitch state fractions with subsetting every 30 minutes at multiple time-points (0, 2.5, and 5 minutes after the start of the subset) and on nanoswitches with open conformations at each timepoint.

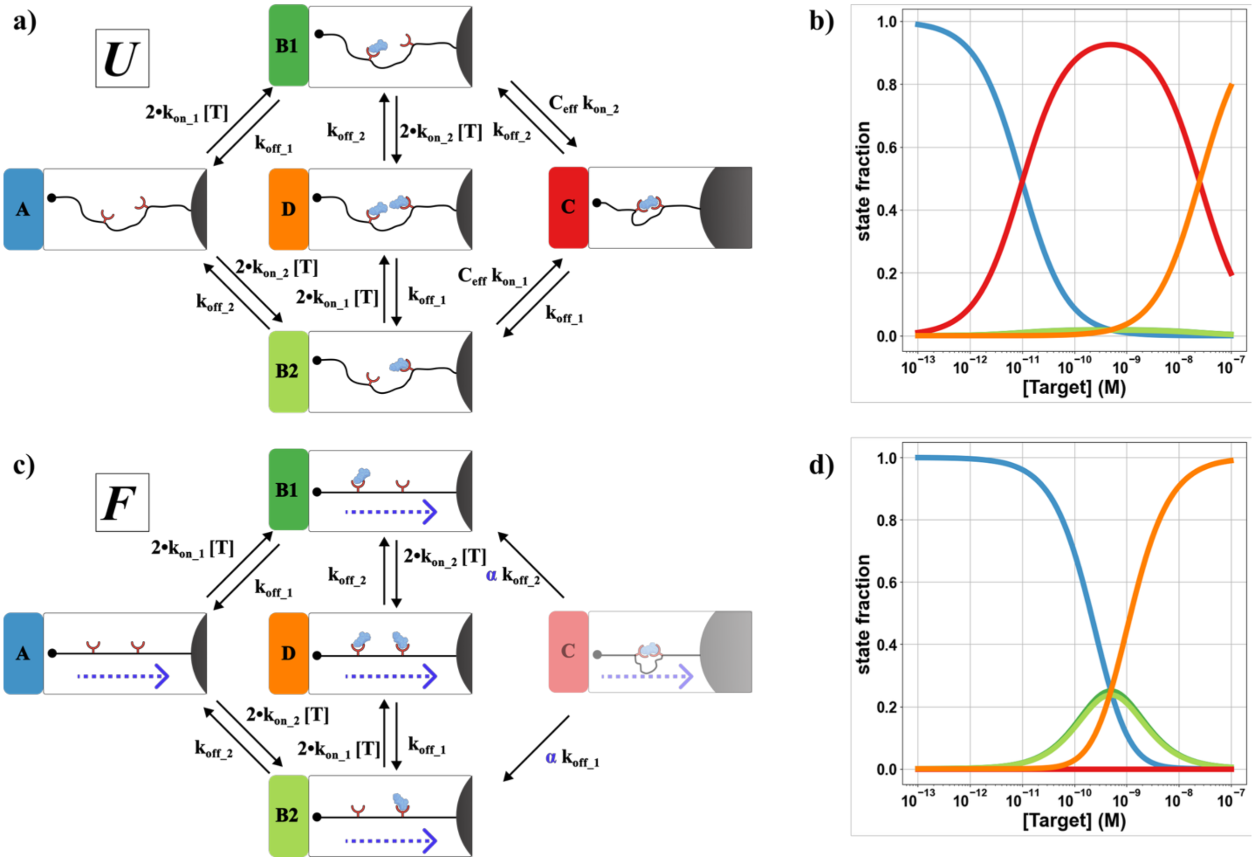


**Supplementary Figure 9:** State space model of equilibrium modeling for nanoswitches with a homodimer target in unforced and forced modes. **a)** State space model for the nanoswitch receptor with a homodimer target operating in the unforced mode with state transitions shown. Here, a scaling factor of two is present in all transitions where a free target is bound by a paratope, which corresponds to the two binding-capable epitopes of the homodimer. **b)** Simulated equilibrium state fraction vs. target concentration for nanoswitches in the unforced mode with $k_{on_1} = k_{on_2} = 1 \cdot 10^6 \ (M \cdot s)^{-1}$, $k_{off_1} = k_{off_2} = 1 \cdot 10^{-3} \ s^{-1}$ and $C_{eff} = 50 \cdot 10^{-9} \ M$ (implicitly $K_{d_1} = K_{d_2}$ = 1 nM). The closed state fraction is shifted towards lower target concentrations (left) by a factor of two compared to the standard case. **c)** State space model for the nanoswitch with a homodimer target operating in the forced mode. **d)** Simulated equilibrium state fraction vs. target concentration for nanoswitches in ***F*** mode with a homodimer target and with $K_d = K_{d_1} = K_{d_2}$ = 1 nM.

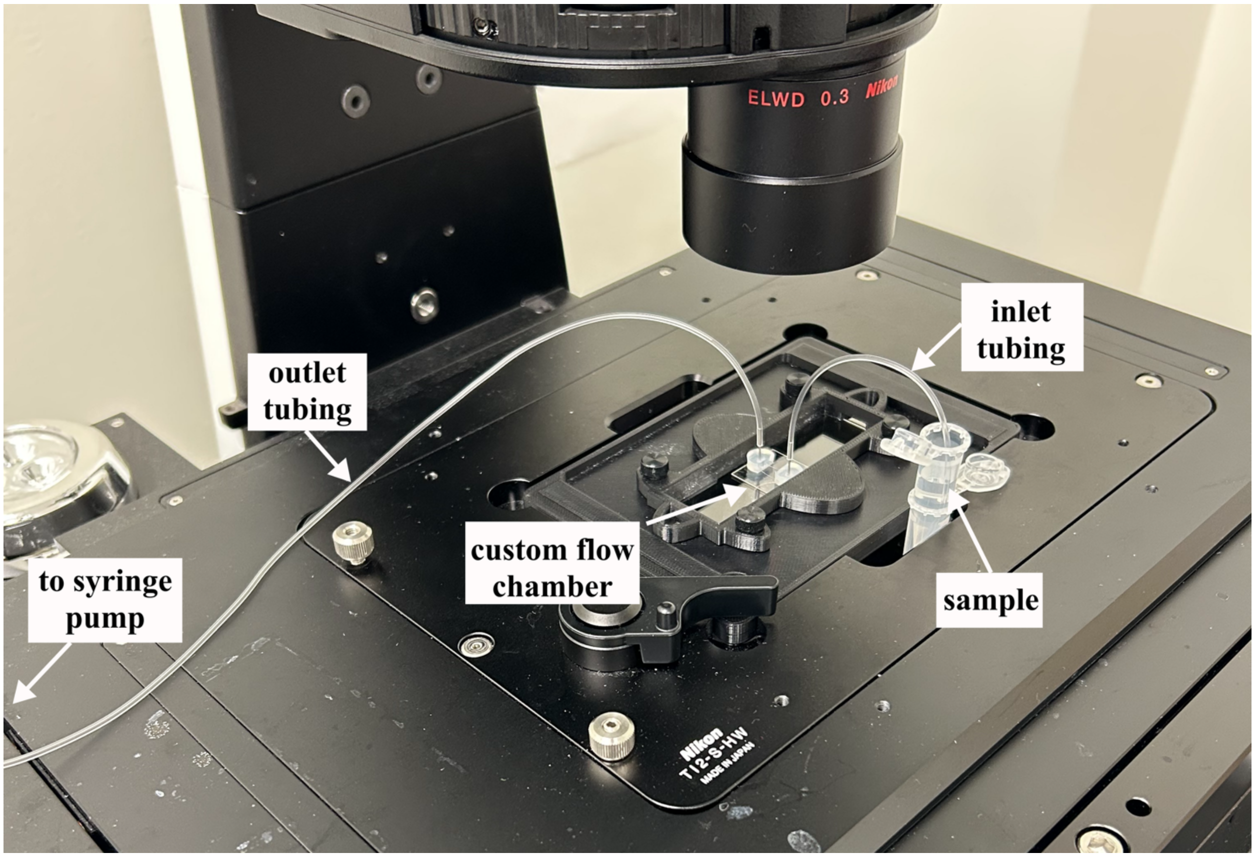


**Supplementary Figure 10:** Picture of MASCS experimental apparatus on brightfield microscope.

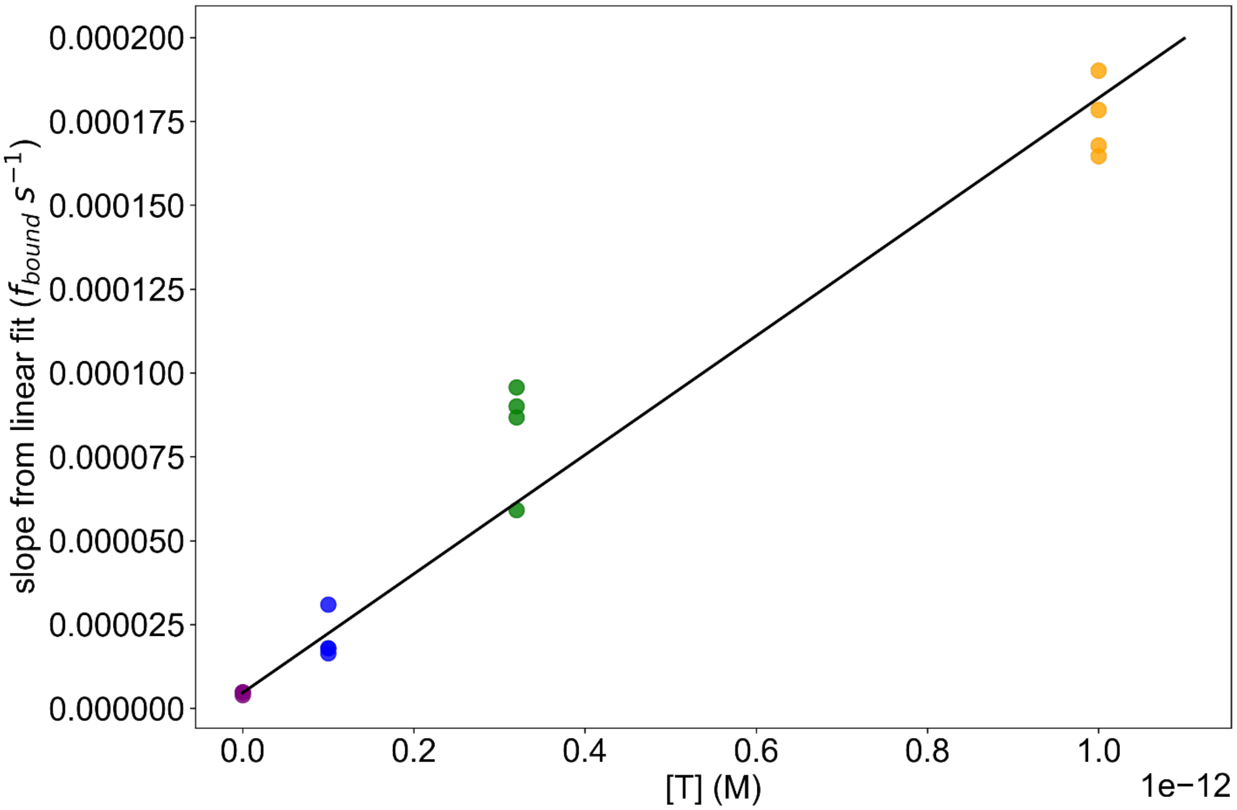


**Supplementary Figure 11**: Fitting of subsetted association traces for 0 fM, 100 fM, 320 fM, and 1 pM from **Figure 4h**. For a given target concentration, the closed state fraction for each of the four subsetted periods is fitted with maximum likelihood, modeling the number of bound receptors at each timepoint as a binomial random variable with the success probability given by a linear model $f(t) = b \cdot t$. The resulting fits of association behavior are then fitted with a linear model with the intercept fixed as the mean of the blank (purple) condition. The 3.2 pM trace from **Figure 4h** is excluded from this fitting due to significant curvature compromising the quality of a linear fit for initial rate. The resulting calibration curve is $fit_{slope}([T]) = 4.58 \cdot 10^{-6} + 1.77 \cdot 10^{8} \cdot [T]$. Given the nanoswitch state space model for a homodimer target (**Figure S9**), this implies $k_{on} \approx 4.44 \cdot 10^{7} \, M^{-1} \, s^{-1}$ for the PDGF-BB binding aptamer paratopes. Limit of Quantification (LOQ), given as the target concentration that produces a slope (signal) of $\mu_{blank} + 10 \cdot \sigma_{blank}$, is 19.8 fM for the 30-minute sensing windows used in the subsetted data of **Figure 4h**.

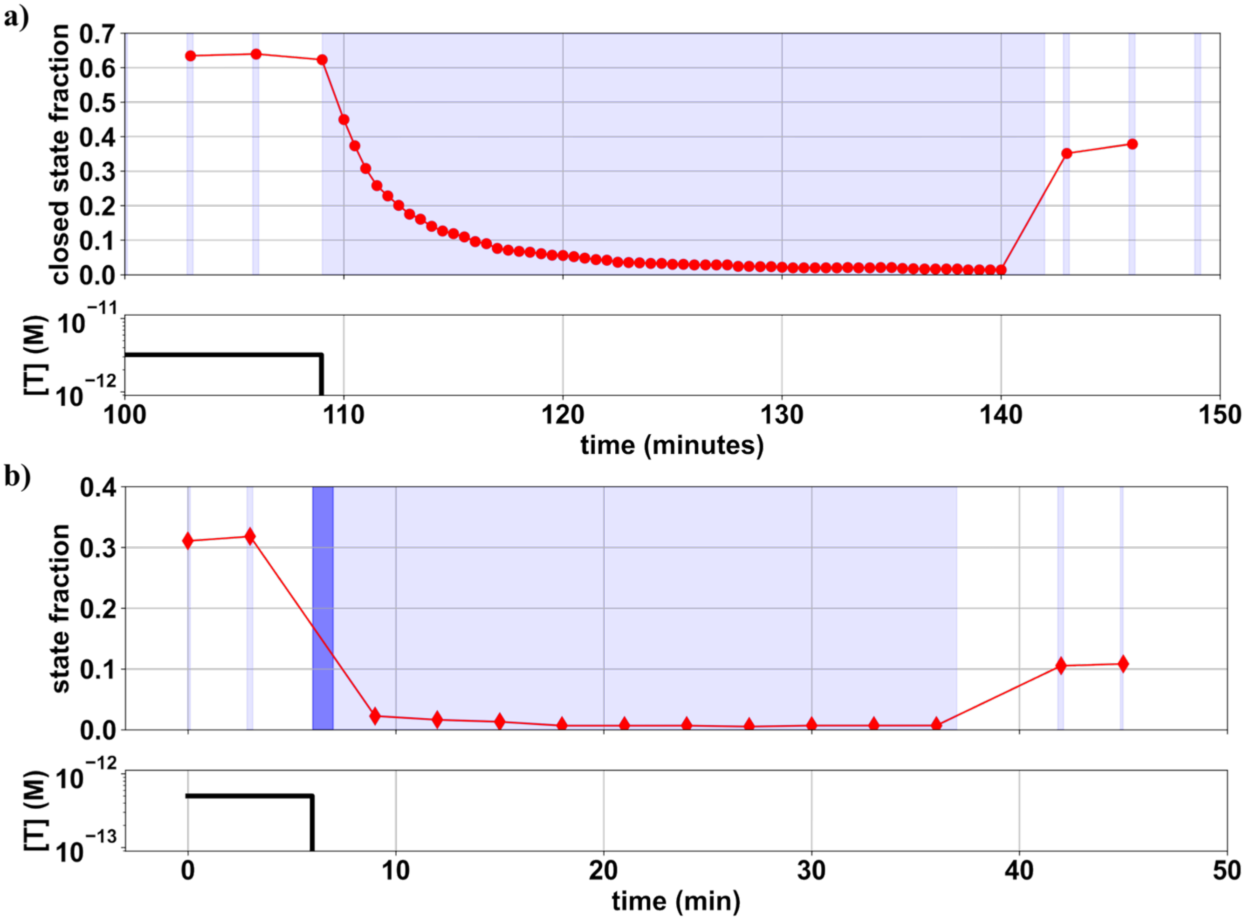



**Supplementary Figure 12**: Comparison of force-induced partial reset with different flow rates. **a)** ‘Low’ flow rate with 50 µL/min sustained flow over 33-minute reset. **b)** ‘High’ flow rate reset with 500 µL/min flow for 1 minute followed by 29 minutes at 50 µL/min sustained flow. The initial period of 500 µL/min flow leads to faster dissociation from the closed state compared to **a**, and the sustained 50 uL/min following prevents transition back to the closed state from singly bound states.

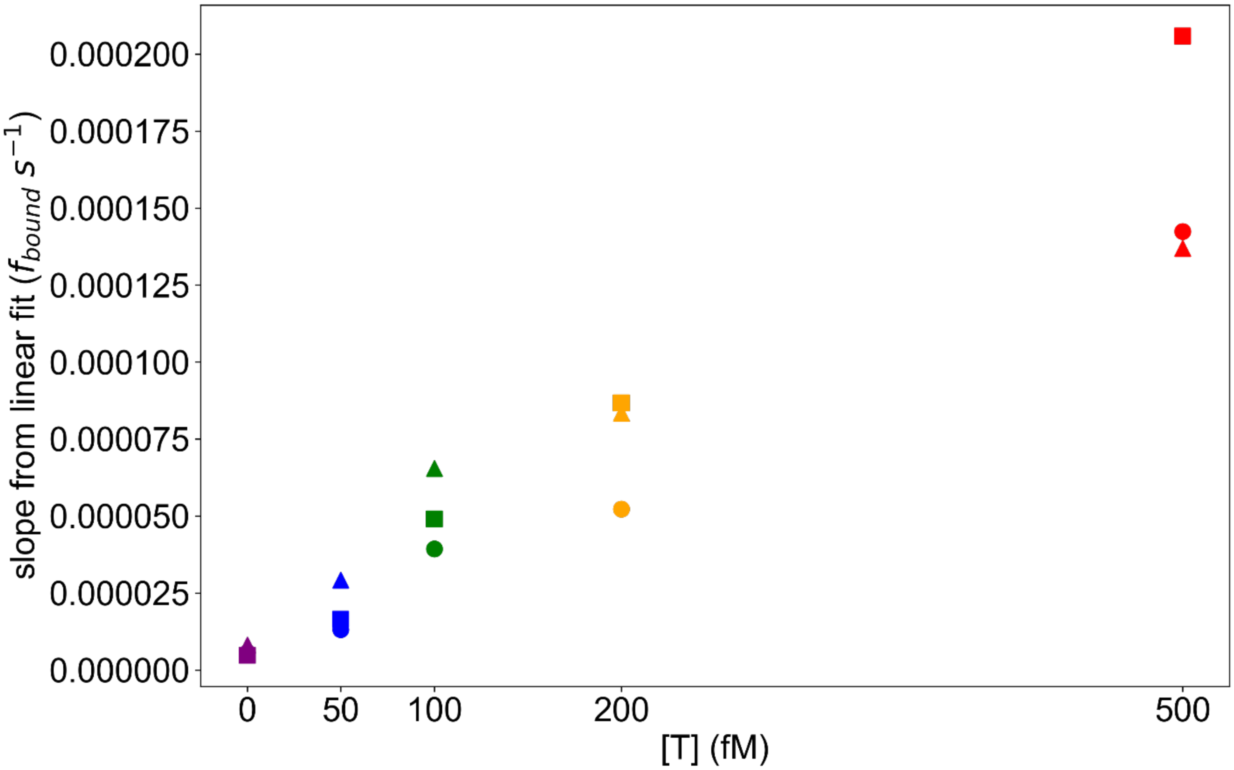


**Supplementary Figure 13**: Fitting of intermittent sensing of PDGF-BB from subsetted traces in **Figure 5a-d**. For each sensing window, the closed state fraction is fitted with maximum likelihood, modeling the number of bound receptors at each timepoint as a binomial random variable with the success probability given by a linear model $f(t) = b \cdot t$. Marker shapes denote which cycle of target concentration profile (**Figure 5a)** the fit sensing window is from: circle denotes first cycle, square denotes second cycle, triangle denotes third cycle.

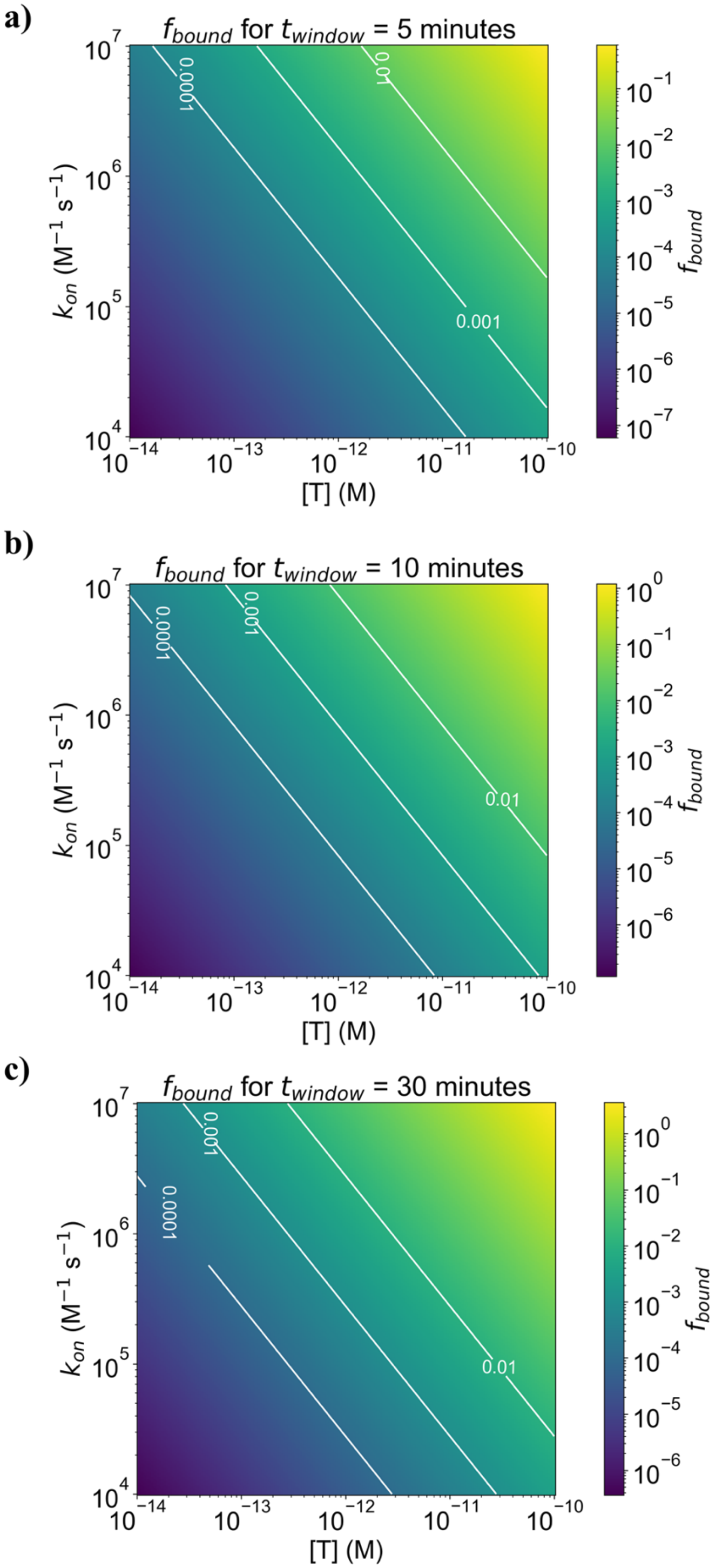



**Supplementary Figure 14:** Effects of paratope on-rate ($k_{on}$), sensing window duration ($t_{window}$) and target concentration ($[T]$) on MASCS fraction bound by the end of a sensing window ($f_{bound}(t_{window})$). $f_{bound}$ is calculated as

$f_{bound}(t_{window}) \approx 2 \cdot k_{on} \cdot [T] \cdot t_{window}$ and is directly related to the LOQ of MASCS (**SI Note 7**). For quantification of target concentration based on the slope of the linear fit of MASCS association behavior during a sensing window, $f_{bound}(t_{window})$ must be sufficiently large. **a)** $f_{bound}$ for $t_{window} = 5$ minutes. **b)** $f_{bound}$ for $t_{window} = 10$ minutes. **c)** $f_{bound}$ for $t_{window} = 30$ minutes. White contour lines show combinations of $k_{on}$ and $[T]$ that result in the overlaid value of $f_{bound}$ for the given $t_{window}$ duration.

| **Sensing Window Period (min)** | **Target Concentration (pM)** | $\boldsymbol{k_{fit}}\ (\boldsymbol{s^{-1}})$ |
| --- | --- | --- |
| 0-30 | 10 | 2.33e-5 $s^{-1}$ |
| 30-60 | 32 | 5.61e-5 $s^{-1}$ |
| 60-90 | 100 | 1.55e-4 $s^{-1}$ |
| 90-120 | 10 | 1.82e-5 $s^{-1}$ |
| 120-150 | 32 | 5.29e-5 $s^{-1}$ |
| 150-180 | 100 | 2.29e-4 $s^{-1}$ |
| 180-210 | 320 | 5.74e-4 $s^{-1}$ |
| 210-240 | 0 (reset) | NA |
| 240-270 | 10 | 2.86e-5 $s^{-1}$ |
| 270-300 | 32 | 7.03e-5 $s^{-1}$ |
| 300-330 | 100 | 1.79e-4 $s^{-1}$ |
| 330-360 | 10 | 2.13e-5 $s^{-1}$ |
| 360-390 | 32 | 4.73e-5 $s^{-1}$ |
| 390-420 | 100 | 1.92e-4 $s^{-1}$ |
| 420-450 | 320 | 5.57e-4 $s^{-1}$ |

**Supplementary Table 1:** Fitted slopes ($k_{fit}$) from simulated subsetted MASCS response in **Figure 3c**. Details of fitting are discussed in **Methods**.
